# 4D Spatiotemporal Multiomic Analyses Reveal Morphogenetic Mechanisms Forming the Early Mammalian Heart

**DOI:** 10.64898/2026.12.10.773117

**Authors:** Qingquan Zhang, Yifan Lu, Haowen Zhou, Dingcheng Yi, Elie N. Farah, Mengchen Wang, Fugui Zhu, Shaina Tran, Qixuan Ma, Junfei Xiong, Chen Yu Li, David Ellison, Sylvia Evans, Xiaojie Qiu, Neil C. Chi

**Author notes:** corresponding authors, Correspondence: Qingquan Zhang, Xiaojie Qiu, Neil Chi. contributed equally (Qingquan Zhang, Yifan Lu).

## Abstract

The formation of the mammalian heart requires the precise coordination of cardiac lineage specification, differentiation, and morphogenetic cell movements. However, how molecularly distinct cardiac progenitors spatially organize and acquire distinct morphogenetic behaviors to generate the complex architecture of the heart remains poorly understood. Here, we establish 4D-CARDIOSPACE, a four-dimensional spatial multiomic atlas of mouse heart development, integrating single-cell transcriptomic and chromatin accessibility profiling with three-dimensional spatial transcriptomics across 11 developmental stages from gastrulation to four-chambered heart formation. By reconstructing approximately 1 million spatially resolved cells, we delineate the emergence, spatial segregation, and progressive reorganization of cardiac progenitors and their differentiated derivatives during heart field formation, cardiogenic mesoderm folding, heart tube looping, and chamber morphogenesis. Integrative morphometric vector field analyses reveal regional differences in predicted cellular movement, with progenitors in the lateral cardiogenic mesoderm exhibiting greater velocity and divergence than those in the medial regions during early heart tube formation. These distinct morphogenetic behaviors are associated with spatially organized gene expression programs, suggesting a molecular basis for the differential morphogenetic properties of cardiac progenitors and their coordinated contributions to heart tube formation. Extending these findings, the atlas also includes 3D MERFISH profiles from gene perturbation experiments that reveal distinct defects in cardiac cell organization and morphogenesis across mutant genotypes. Together, our study establishes a comprehensive spatiotemporal framework linking cardiac lineage heterogeneity, gene regulatory landscapes, and tissue morphogenesis, providing a foundation for understanding the cellular and molecular mechanisms underlying mammalian heart formation and congenital heart disease.

## Introduction

Organ morphogenesis requires coordinated integration of lineage specification, cell-cell communication, and tissue mechanics. The vertebrate heart exemplifies this complexity: cardiac progenitors emerge from nascent mesoderm in bilateral domains and converge at the embryonic midline to form an arch-like cardiogenic mesoderm, which subsequently undergoes coordinated folding and remodeling to produce the primitive heart tube, the structural precursor of the four-chambered heart^1–5^. Rather than representing a uniform sheet of progenitors, recent genetic and single-cell transcriptomic analyses have revealed that the cardiogenic mesoderm is a spatially organized, molecularly pre-patterned structure whose topographic organization anticipates the future architecture of the heart^6–9^. Within this arch-like structure at cardiac crescent stage (E7.75-8.0), three spatially and molecularly distinct progenitor populations can be distinguished^6,7,10–13^. The central domain, conventionally known as the cardiac crescent (CC), is populated predominantly by cardiac crescent-related cardiomyocyte (CC-CM) progenitors^1,8,10,14^. Medial to the crescent lie second heart field (SHF) progenitors, which maintain lineage multipotency and go on to contribute to the outflow tract, right ventricle, interventricular septum, and atrial structures^8,11,13^. Lateral to the crescent, at the interface of splanchnic and extraembryonic mesoderm, resides the recently described juxtacardiac field (JCF), a multilineage branch of the first heart field (FHF) lineage, hereafter referred to as JCF/FHF^1^. Distinguished from SHF progenitors by both their spatial location and lineage output, the JCF/FHF progenitors contribute to left ventricle, atrioventricular structures, and non-myocardial derivatives including the epicardium and pericardium^1,6,8^. Early-differentiating cardiomyocytes within the cardiac crescent (CC-CM) are thought to establish a septal scaffold and may coordinate the integration of FHF/JCF and SHF progenitors, collectively driving the morphogenetic transformation of the cardiogenic mesoderm into the heart tube^1,15–18^. Despite substantial progress in characterizing these progenitor populations and their lineage contributions, critical gaps remain. How these molecularly distinct populations are spatially organized within the cardiogenic mesoderm, and how coordinated cell behaviors, intercellular signaling and gene regulatory networks drive the transformation of this patterned cell sheet into a three-dimensional heart tube, remain to be defined. Resolving these mechanisms is essential both for reconstructing the morphogenetic logic that establishes the structural blueprint of the heart, and for understanding how disruptions to these early programs give rise to congenital heart disease.

Emerging technologies offer some solutions to these questions, but each addresses only discrete aspects of the problem and remains subject to limitations. For instance, single-cell RNA sequencing (scRNA-seq) has enabled genome-wide transcriptional profiling at single-cell resolution^6,8,9,12,19^, but tissue dissociation destroys the spatial context necessary to interpret how cell identity relates to position within developing tissues. Conversely, live imaging approaches preserve spatiotemporal dynamics but provide limited molecular resolution required to define cell states or characterize regulatory networks driving morphogenesis^16,17,20^. Recent advances in spatial transcriptomic technologies, such as Multiplexed Error-Robust Fluorescence *in Situ* Hybridization (MERFISH)^15^, now allow high-resolution mapping of gene expression within intact tissues; yet, most implementations remain confined to two-dimensional sections^21,22^ and therefore cannot fully capture the three-dimensional cellular rearrangements, as well as tissue morphogenesis, such as cardiogenic mesoderm folding, directed progenitor migration, and tissue remodeling, which dynamically shape the developing heart.

Here, we integrate MERFISH imaging of serial tissue sections with computational three-dimensional (3D) reconstruction using Spateo^23,24^ to establish a four-dimensional (4D) framework for investigating mammalian heart development at single-cell resolution. By combining spatial transcriptomic profiling with single-cell multiome analysis, we generated a comprehensive and dynamic spatial multiomic atlas spanning gastrulation through four-chambered heart formation (E6.75-12.5). This framework enables systematic characterization of the gene regulatory landscapes, spatial organization, and developmental dynamics of cardiac progenitors and their differentiated derivatives. Our 3D reconstructions reveal the progressive emergence and spatial organization of distinct cardiac progenitor fields, their reorganization during cardiogenic mesoderm folding and heart tube formation, and the subsequent regionalization of cardiomyocyte populations during heart tube looping and chamber morphogenesis. By integrating spatial gene expression with morphometric vector field analyses, we further identify distinct predicted morphogenetic behaviors among cardiac progenitor populations and reveal spatially organized transcriptional programs associated with these behaviors. These findings suggest that cardiac progenitor heterogeneity extends beyond lineage specification to encompass distinct morphogenetic properties that may contribute to coordinated tissue folding. Furthermore, comparative 3D MERFISH analyses of control and mutant hearts reveal distinct changes in cardiac cell composition and spatial organization across genetic perturbations. Together, our study establishes a comprehensive 4D spatial multiomic framework linking cardiac lineage specification, gene regulatory landscapes, and tissue morphogenesis, providing a foundation for understanding mammalian heart development and the developmental origins of congenital heart disease.

## Results

### Single-cell multiome analysis reveals gene regulatory landscapes of cardiac lineages in the developing mouse heart

To investigate the underlying gene regulatory mechanisms of how diverse cardiovascular lineages differentiate and form complex structures that are vital for regulating heart function, we investigated the transcriptomic and epigenomic landscape of the specific cell populations that develop the mammalian heart. To this end, single cell multiome (joint snATAC/RNA-seq) analysis was conducted on mouse embryos and hearts from cardiac crescent stage (∼E7.75-8.0) through E12.5, spanning the critical developmental period during which cardiac progenitors are specified within the mesoderm and subsequently differentiate into distinct cell populations that contribute to forming the four-chambered heart (**Figure 1A; Figure S1A**-**E; Table S1**). Specifically, whole embryos were harvested at E7.75-8.0 to examine developmental cell populations participating in early cardiogenesis, whereas cardiac-related and surrounding tissues were carefully dissected between E8.5-12.5 to focus on investigating distinct cell populations organizing into structures critical for maintaining heart function. A total of 109,695 single nuclei were recovered across five developmental stages (**Figure S1A-E; Table S1**), thus enabling the broad interrogation of developmental cell populations participating in mammalian heart development. These single-cell multiome data were clustered by transcriptional profile at each stage, and cell clusters were annotated using both well-established marker genes and cross-referenced with previously published datasets^25,26^, in order to identify specific developmental cell populations (**Figure S1**). In total, we identified 59 distinct cell populations, including 7 ectoderm-derived, 6 endoderm-derived, and 46 mesoderm-derived cell populations (**Figure S1 and S2A; Table S2**). Among mesodermal populations, we identified 35 cell populations directly involved in heart development. These cell populations comprise heart field progenitors (cardiac crescent-related cardiomyocyte progenitors [CC-CM], anterior second heart field [aSHF], posterior second heart field [pSHF], first heart field/juxta-cardiac field [FHF/JCF]), 10 cardiomyocyte (CM) populations, 6 endothelial populations, and 15 mesenchymal populations^6,8,26,27^ (**Figure S2A; Table S2**). While many of the cell populations aligned with those previously described during early embryogenesis and heart development (**Figure S1F**-**I**)^25,26,28^, additional cell populations were identified and annotated at specific development stages. In particular, we discovered two developmental ventricular cardiomyocyte populations (vCM1 and vCM2) at E8.5 that expressed canonical ventricular cardiomyocytes markers (*Myl2*, *Tnnt2*), but could also be distinguished by distinct transcriptional signatures. vCM1 displayed high expression of right ventricular (RV) markers (*Cck*, *Pln*)^26,28^, whereas vCM2 exhibited elevated expression of the left ventricular (LV) marker *Hand1*^28^ (**Figure S1B**). Additionally, we also identified two cell populations at E8.5 and E9.5 that displayed transcriptional profiles similar to that of the pericardium (Peri) and septum transversum (ST) including *Twist1, Prrx1, Pppr2r2b* and *Lhx2*, *Alcam* genes, respectively^29,30^ (**Figure S1B, C**).

**Figure 1.**
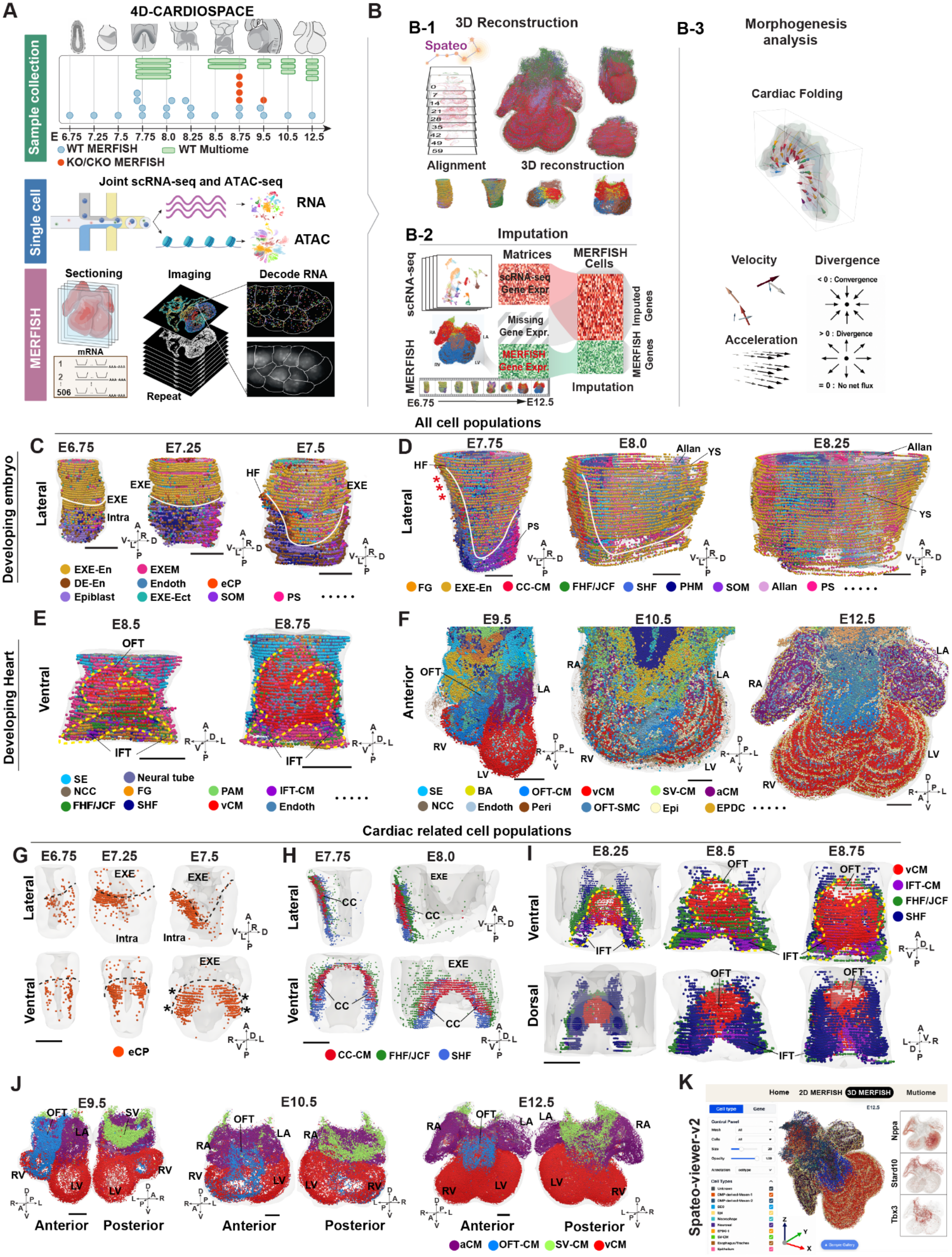
High-resolution 4D transcriptomic cell atlas of early developing mouse hearts. (A) Schematic of 4D-CARDIOSPACE experimental design and data collection. Mouse embryos/heart tissues from E6.75 to E12.5 (11 time points, with replicates; upper panel) were collected for single-cell RNA-seq and ATAC-seq multiomic profiling (middle panel), as well as MERFISH analysis (bottom panel). Details are also provided in Table S1. (B) The complementary suite of computational analyses performed in this study. (B-1) Spateo-based^23^ 3D tissue reconstruction and spatiotemporal mapping of the developing heart. (B-2) Tangram^39^ integration of 3D MERFISH and scRNA-seq to map spatiotemporal RNA expression patterns in three-dimensional space across multiple developmental stages. (B-3) Cardiac morphogenesis mapping using vector field analysis via differential geometry analyses. (C-F) Three-dimensional cell atlas of embryos (C, D, lateral view) and hearts (E, ventral view; F, anterior view) from E6.75 to E12.5, illustrating the spatiotemporal organization of distinct cell populations throughout development. A legend is provided for the cell populations in each panel. Embryos at E6.75-8.5 were collected with extra-embryonic tissue intact. Red asterisks (D) indicate ventral tissue invagination; white lines (C, D) demarcate the boundary between intra- and extra-embryonic tissues; yellow dashed lines (E) outline the heart tube at E8.5 and E8.75. Scale bar, 200 µm. (G-J) 3D visualizations of cardiac related cell populations illustrate the spatial and temporal distribution of cardiac progenitors and cardiomyocytes across developmental time. The light grey mesh outlines the tissue and depicts the overall morphology of the sample. Black asterisks (G) indicate bilateral wings of the early cardiogenic mesoderm; Black dashed lines (G) demarcate the boundary between intra- and extra-embryonic tissues. The yellow dashed line (I) outlines the heart tube structure. Scale bar, 200 µm. (K) A user-friendly interactive online viewer for the 3D embryo and heart cell atlas and gene expression profiles. Orientation: A (anterior), P (posterior), D (dorsal), V (ventral), L (left), R (right). Allan, allantois; ATAC, assay for transposase-accessible chromatin; BA, branchial arches; CARDIOSPACE, Cell Atlas Resolving Dynamic Interactions and Origins via Spatial Profiling Across Cardiac Embryogenesis; CC, cardiac crescent; CC-CM, cardiac crescent cardiomyocytes; CP, cardiac progenitor; DE-En, definitive endoderm; Endoth, endothelial cells; Epi, epicardium; EPDC, epicardium-derived cells; EXE, extra-embryonic; EXE-Ect, extraembryonic ectoderm; EXE-En, extraembryonic endoderm; EXEM, extraembryonic mesoderm; FG, foregut; FHF/JCF, first heart field/juxta-cardiac field; HF, head fold; IFT, inflow tract; IFT-CM, inflow tract cardiomyocytes; Intra, intra-embryonic; LA, left atrium; LV, left ventricle; NCC, neural crest cells; OFT, outflow tract; OFT-CM, outflow tract cardiomyocytes; OFT-SMC, outflow tract smooth muscle cells; PAM, paraxial mesoderm; eCP, early cardiac progenitors; PHM, pharyngeal mesoderm; PS, primitive streak; RA, right atrium; RV, right ventricle; SE, surface ectoderm; SHF, second heart field; SOM, somitic mesoderm; SV-CM, sinus venosus cardiomyocytes; vCM, ventricular cardiomyocytes; YS, yolk sac.

To complement transcriptomic profiling, we leveraged the multiome data to characterize chromatin accessibility across the 59 identified cardiac cell populations. Aggregating ATAC-seq profiles across all cell populations identified 525,367 candidate cis-regulatory elements (cCREs), collectively spanning ∼7% of the mouse genome (**Table S3**). The majority of these cCREs resided outside promoter regions, with 39.87% mapping to distal intergenic regions, 29.37% to intronic regions and 14.06% to the first intron, whereas only 7.55% overlapped annotated promoter regions (**Figure S2B**). Differential chromatin accessibility analysis revealed 349,570 cCREs displaying cell-type specificity (log₂FC ≥ 1; adjusted *p* < 0.05) including regulatory elements with restricted accessibility at genomic loci of lineage-specific genes expressed in a corresponding cell population specific manner (**Figure S2C, D; Table S3**).

Since cardiac progenitors derived from distinct developmental heart fields give rise to specific cardiac cell lineages and anatomical structures of the heart, we next compared chromatin accessibility across these progenitor populations to delineate heart field progenitor specific cCREs (**Figure S2E**). Differential analysis revealed distinct sets of regulatory elements enriched in each heart field progenitor. Gene Ontology analysis of cCRE-associated target genes further supported these developmental distinctions (**Figure S2E**). CC-CM-enriched cCREs were predominantly linked to cardiac muscle development and morphogenesis, consistent with activation of cardiomyocyte differentiation programs. In contrast, aSHF-, pSHF-, and FHF/JCF-specific cCREs were associated with broader developmental processes, including extracellular structure organization, reflecting the signaling competence and morphogenetic plasticity characteristic of multipotent cardiac progenitors. Analysis of motif enrichment within the heart field progenitor specific cCREs revealed distinct transcriptional regulators associated with each progenitor (**Figure S2F; Table S4**). FHF/JCF progenitors exhibited strong enrichment of GATA4/6 motifs, consistent with the established roles of these factors in cardiomyocyte specification and proepicardial development^31,32^. aSHF and pSHF populations were enriched for EBF1/3 and MEIS1/2 motifs, respectively, along with HOXA10/13 motifs in pSHF, reflecting SHF identity and anteroposterior patterning^33,34^. CC-CM showed preferential enrichment of MEF2B/C and TBX5 motifs, in agreement with their role in activating cardiomyocyte differentiation. Transcription factor expression analysis across these heart field progenitors corroborated these motif enrichment findings, demonstrating that each regulator was preferentially upregulated in its respective progenitor population (**Figure S2G**).

In summary, our multiome analysis of the developing mouse heart offers a comprehensive transcriptomic and chromatin accessibility cell atlas of the wide spectrum of cell populations participating in developing a functioning four-chambered mammalian heart (**Figure S1 and S2**). However, the underlying mechanisms by which these diverse cell populations interact and organize into complex anatomical structures essential for heart function and specialization remain to be elucidated.

### Three-dimensional reconstructions of spatially resolved cell populations illuminate their organization in the developing mouse embryo and heart

To understand how developmental cell populations spatially organize and integrate to form the mammalian heart, we performed MERFISH imaging combined with 3D reconstruction spanning from E6.75 to E12.5^15,35^ in order to generate a comprehensive 4D Cell Atlas Resolving Dynamic Interactions and Origins via Spatial Profiling Across Cardiac Embryogenesis (4D-CARDIOSPACE) (**Figure 1A, B**). This spatiotemporal 4D framework enabled systematic exploration of morphogenetic cell movements, cell-cell interactions, and gene regulatory networks underlying cardiac morphogenesis (**Figure 1B**). To identify gene signatures distinguishing individual cell populations involved in heart development including cardiac progenitors, their differentiated derivatives, and neighboring non-cardiac cell types interacting with these cardiac lineages, we applied two marker gene selection methods for gene-panel design, NS-Forest2^36^ and Spapros^37^ to an integrated single-cell transcriptomic dataset. This dataset combined our single-cell multiome data, which provided expanded representation and high-resolution of developmental cardiac populations (**Figure S1A**-**E**), with previously published scRNA-seq datasets that captured the broader cellular milieu of the developing heart but contained comparatively fewer cardiac cell populations^25^ (**Figure S1F**-**I**). As a result, we compiled a total of 506 genes that could be used to identify and spatially map these cell populations during heart development (**Figure S3; Table S5**). Consequently, MERFISH probes were systematically designed to target this curated gene set and applied across continuous serial tissue sections spanning the mouse embryo from E6.75 to E8.0, as well as to the developing heart from E8.25 through E12.5 (**Figure 1A**). Following cell segmentation and adaptive filtering, we obtained approximately 1 million cells from 11 developmental time points spanning 25 samples including both wildtype and perturbed hearts. RNA transcript levels detected by MERFISH were highly correlated between experimental replicates (**Figure 1A; Figure S4A**-**C**). Confirming our findings, these imaged MERFISH genes displayed similar spatial expression patterns compared to those observed by Stereo-seq (**Figure S4D**). On average, 124 transcripts from 37 genes per cell were detected by MERFISH analysis, whereas only 20 transcripts from 20 genes per cell were discovered by Stereo-seq using the same target gene list, highlighting the high RNA capture efficiency of MERFISH (**Figure S4E, F**).

A graph-based clustering method^38^ was then applied to the MERFISH single-cell expression data to identify specific cell clusters which were annotated based on known cell type specific gene markers (**Figure S5**). In total, we identified 84 distinct cell populations across the early stages of heart development and morphogenesis including 38 cardiac-related and 46 non-cardiac cell populations (**Figure S5; Table S6**). Among the cardiac-related populations, which were predominantly mesoderm-derived, we identified a diverse array of subpopulations encompassing 4 cardiac progenitors, 5 cardiomyocytes, 13 endothelial cell populations, and 16 cardiac mesenchymal populations. Of the non-cardiac cell populations, 13 ectoderm-derived populations, 11 endoderm-derived populations, and 22 non-cardiac mesoderm-derived populations were observed. Further integration of these MERFISH results with our single cell multiome data demonstrated a strong correspondence between corresponding cell populations, enabling the imputation and spatial localization of additional genes not directly profiled by MERFISH (**Figure S6**)^39^.

To reconstruct the three-dimensional (3D) organization of gene expression during early mouse development, we applied an enhanced Spateo pipeline^23^ to computationally align and integrate serial MERFISH sections. This yielded 25 3D spatial transcriptomic reconstructions spanning 11 developmental stages including embryo-wide maps from E6.75 to E8.0 and heart-focused maps from E8.25 to E12.5 (**Figure 1A, C**-**F**). Local deformations were corrected using information from adjacent sections, improving reconstruction accuracy. The resulting 3D maps faithfully recapitulated overall embryonic and cardiac morphology (**Figure 1C**-**J**), and projection of annotated cell populations onto these reconstructions revealed their spatial organization into discrete embryological and anatomical structures, with cell population distributions closely mirroring morphological features within each sample. For example, cardiomyocyte populations spatially delineate the forming heart tube and emerging heart chambers, while extra-embryonic mesoderm, endoderm, and ectoderm are faithfully confined to their respective extra-embryonic compartments, together reflecting the precise anatomical boundaries expected at each developmental stage (**Figure 1C**-**J****; Figure S7**).

3D reconstructed embryos at E6.75-7.5 exhibited the characteristic cylindrical egg-cylinder architecture with all three primary germ layers intact, despite partial loss of the posterior domain (**Figure 1C**)^40^. The ectoderm comprised extra-embryonic ectoderm (EXE-Ect) in the extra-embryonic region and epiblast-derived ectoderm intra-embryonically, with spatial patterning already evident through the segregation of anterior and caudal epiblast populations (aEpiblast, cEpiblast) (**Figure S7A**). The endoderm was similarly regionalized with a dense sheet of extra-embryonic endoderm (EXE-En) overlaying extra-embryonic tissues, while sparse intra-embryonic cells marked the nascent definitive endoderm (DE-En) (**Figure S7B**). Mesodermal cells expanding through the primitive streak (PS), extended from intra-embryonic (Intra) into extra-embryonic (EXE) territories (**Figure S7C, D**). Specifically, haemato-endothelial progenitors (HEM-End) and blood progenitors were predominantly localized within the extraembryonic region (**Figure S7D**), whereas intraembryonic mesodermal derivatives, including the pharyngeal mesoderm (PHM) and somitic mesoderm (SOM), occupied the anterior and dorsal intraembryonic regions, respectively (**Figure S7C, D**). Additionally, the allantois (Allan) was observed at the dorsal boundary between the intraembryonic and extraembryonic regions (**Figure S7D**). Early cardiac progenitors (eCPs), marked by *Gata5, Hand2,* and *Myl7* expression (**Figure S5A**), first appeared at E6.75 as dispersed bilateral populations emerging from the nascent mesoderm at the anterior and lateral margins of the intra-embryonic mesoderm (**Figure 1G and Figure S7C**, orange cells), consistent with previous reports^7,41,42^. By E7.25, these dispersed progenitors became progressively restricted to the anterolateral regions near the extra-embryonic/intra-embryonic boundary (**Figure 1G; Figure S7C**), and were surrounded by EXEM, LPM (Lateral plate mesoderm), and PHM cells (**Figure S7C**), suggesting that these neighboring populations may play a critical role in eCP specification and heart field formation, and could contribute to their differentiation. As development progressed, they organized into two bilateral wings at E7.5 (**Figure 1G and Figure S7C**, orange cells, asterisk).

Between E7.5 and E8.25, our 3D reconstruction revealed that the embryo acquired morphologically distinct intra- and extra-embryonic compartments, coinciding with the emergence of the head fold (HF) and ventral tissue invagination (**Figure 1C, D and Figure S7A**, red asterisks). Surface ectoderm (SE) first appeared at the intra-/extra-embryonic boundary at E7.25 as two spatially distinct populations - anterior SE (aSE) and posterior SE (pSE) - overlaying the aEpiblast and cEpiblast, respectively. By E7.5-7.75, the aSE had further resolved into ventral and dorsal cranial surface ectoderm (vCSE, dCSE) subpopulations (**Figure S7A**). Concurrently, EXE-En became progressively confined to the outer surface of the extra-embryonic tissue, while DE-En expanded within the embryo and differentiated into distinct foregut progenitors, including dorsal and ventral foregut (dFG and vFG) populations, to form the nascent gut tube at E7.75 (**Figure S7B**). Finally, early cardiac progenitors (eCPs) extended toward and converged at the embryonic midline on the anteroventral side, where they eventually fused to form the arch-like cardiogenic mesoderm at E7.75 (**Figure 1G, H; Figure S7C**). By this stage, they began to diversify into more committed cardiac progenitor populations, including the following heart field progenitors: CC-CM, FHF/JCF, and SHF (**Figure 1H; Figure S7C**).

Our 3D reconstructions from E8.5-8.75 revealed a distinct S-shaped structure (**Figure 1E, I**, dashed line), indicating the formation of the heart tube and the beginning of the morphological looping. By E9.5-12.5, the four cardiac chambers and the outflow tract (OFT) were fully delineated (**Figure 1F, J**). During this period, cardiomyocytes diversified into multiple subpopulations including inflow tract cardiomyocytes (IFT-CM), sinus venosus cardiomyocytes (SV-CM), outflow tract cardiomyocytes (OFT-CM), atrial cardiomyocytes (aCM), and vCM, which initially organized within the linear heart tube between E8.25 and E8.75 and progressively contributed to chamber morphogenesis by E9.5 (**Figure 1I, J**). In parallel with cardiomyocyte differentiation, several non-cardiomyocyte lineages emerged within and surrounding the developing heart tube and chambers, including endothelial derivatives such as endocardial (Endo), blood vessel endothelial cells (BEC), and valve endothelial cells (VEC), as well as mesenchymal lineages including the proepicardium (Proepi), epicardium (Epi), and valve interstitial cells (VICs) (**Figure S7E, F**).

Together, these findings established a comprehensive, dynamic 3D single-cell atlas spanning all critical stages of early heart development from primitive streak formation at E6.75 to chambered heart morphogenesis by E12.5. This spatial 3D cell atlas captures the spatiotemporal gene expression, emergence, diversification, and organization of all major cardiac cell lineages as well as non-cardiac cell lineages associated with the developing heart. To facilitate data access and community exploration, we adapted interactive web-based visualization tools, Spateo -viewer (http://4dmerfish.aristoteleo.com/index.html), to enable three-dimensional spatial transcriptomics visualization and analysis within the established 3D reference system (**Figure 1K**).

### Nascent mesodermal cells converge to generate spatially distinct heart field progenitor populations

To interrogate the heterogeneity and complexity of the spatial organization of cardiac developmental cell populations underlying the formation and morphogenesis of the developing heart, we analyzed their dynamic spatiotemporal distribution across key stages of embryonic heart development, including early cardiac progenitor (eCP) emergence from the nascent mesoderm and cardiac lineage specification (E6.75-7.75), the morphogenetic folding of the arch-like cardiogenic mesoderm to form a hemi-tubular heart structure (E7.75-8.25), linear heart tube elongation and looping (E8.25-8.75), and subsequent heart chamber morphogenesis (E9.5-12.5) (**Figure 2A**)^8,17,42^. Recent scRNA-seq and lineage tracing studies have shown that eCPs at early gastrulation may be molecularly specified to become distinct developmental heart fields^6,7,12,42^, yet how these eCPs are spatially organized prior to their positioning into heart field domains during early gastrulation remains unclear. To further investigate the spatial emergence of eCPs within the early cardiogenic mesoderm, we subclustered eCPs at E6.75-7.6 (**Figure S5A**) and identified three major subpopulations that were related to heart field progenitors: eCP1 (*Myl7*, *Ttn*), eCP2 (*Hand1*, *Pmp22*, *Twist1*), and eCP3 (*Irx3*, *Irx5*, *Foxc1*, *Tbx1*). These eCPs corresponded to the more established CC-CM, FHF/JCF, and SHF progenitors, respectively, based on their marker genes (**Figure S8A**-**C**), confirming that heart field lineage fate is specified as early as the gastrulation stage. These early progenitor cell populations displayed distinct regional distributions across developmental stages (**Figure 2B**-**D**). At E6.75, early cardiac progenitors were broadly distributed throughout the bilateral region of the embryo, with FHF/JCF-related eCP2 and SHF-related eCP3 cells displaying enrichment on the extra-embryonic and intra-embryonic regions, respectively (**Figure 2B, C**). By E7.25, the FHF/JCF-related eCP2 and SHF-related eCP3 subpopulations had become more spatially restricted, whereas CC-CM-related eCP1 cells remained interspersed between them. At E7.6, the CC-CM-related eCP1 subpopulation refined its spatial distribution to the central portions of the cardiogenic mesoderm region between domains containing FHF/JCF-related eCP2 and SHF-related eCP3 cells (**Figure 2B, C**, arrow). Because CC-CM-related eCP1 cells represent the earliest differentiating cardiomyocytes, their dispersed spatial distribution, intermingled with both FHF/JCF-related eCP2 and SHF-related eCP3 subpopulations before E7.5, indicates that these early differentiating cardiomyocytes may arise from both FHF/JCF and SHF derived lineages, suggesting a SHF progenitor contribution to cardiomyocyte specification before cardiac crescent formation.

**Figure 2.**
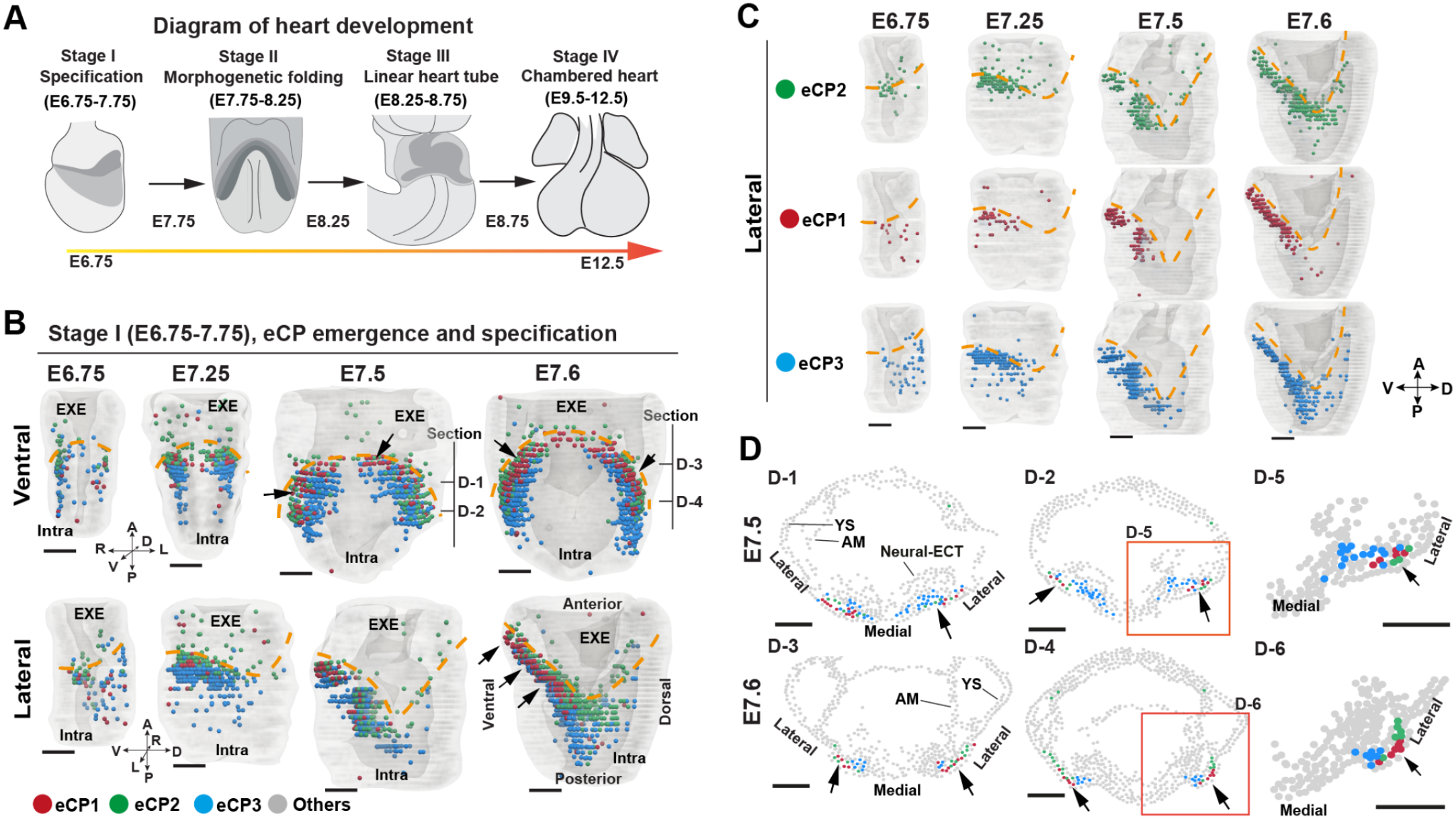
Spatiotemporal organization of early cardiac progenitor cells during the cardiac lineage emerge from the nascent mesoderm. (A) Schematic illustrating four major stages of heart development: Stage I (E6.75-7.75), early cardiac progenitor (eCP) emergence and cardiac lineage specification; Stage II (E7.75-8.25), morphogenetic folding of arch-like cardiogenic mesoderm and hemi-tubular heart tube formation; Stage III (E8.25-8.75), heart tube elongation and looping; Stage IV (E9.5-12.5), heart chamber formation. (B) 3D MERFISH imaging and reconstruction of E6.75-7.6 embryos, showing the emergence of early cardiac progenitors eCP1, eCP2, and eCP3 from ventral (top) and left (bottom) perspectives. Orange dashed lines demarcate the intra- and extra-embryonic boundary; black arrows indicate the central cardiogenic mesoderm region. Scale bar, 100 µm. (C) Spatial mapping of individual early cardiac progenitor subpopulations onto lateral views of reconstructed 3D MERFISH embryos of E6.75, E7.25, E7.5, and E7.6. Orange dashed lines demarcate the intra- and extra-embryonic boundary. Scale bar, 100 µm. (D) Transverse MERFISH sections of E7.5 (D1, D2) and E7.6 (D3, D4) embryos showing the spatial localization of eCP1, eCP2, and eCP3 pre-cardiac progenitor cells, corresponding to the section planes indicated in (B). Higher-magnification views of the boxed regions in D2 and D4 are shown in D5 and D6, respectively. Black arrows indicate the central cardiogenic mesoderm region. Scale bar, 100 µm. Orientation: A (anterior), P (posterior), D (dorsal), V (ventral), L (left), R (right). AM, amnion; Allan, allantois; EXE, extra-embryonic; Intra, intra-embryonic; Neural-Ect, neural ectoderm; eCP, early cardiac progenitors; YS, yolk sac.

### Morphological remodeling of heart field progenitors during arch-like cardiogenic mesoderm-to-heart tube transition

After forming distinct developmental heart fields specified from nascent mesoderm, the heart fields undergo progressive morphogenetic folding between E7.75 and E8.25, to create a transient hemi-tubular structure, also referred to as the transverse heart tube^17^. To illuminate the dynamic cellular organization of different heart field progenitor populations that drive this morphogenetic transformation, we mapped and analyzed the detailed spatial arrangement of their subpopulations as the heart progressed from the arch-like cardiogenic mesoderm to the hemi-tubular structure. From this analysis, we resolved the spatial distribution of six distinct subpopulations contributing to this developmental event: CC-CM, aSHF1, aSHF2, pSHF, FHF/JCF1 and FHF/JCF2 (**Figure 3A**-**E****; Figure S8D**-**F**).

**Figure 3.**
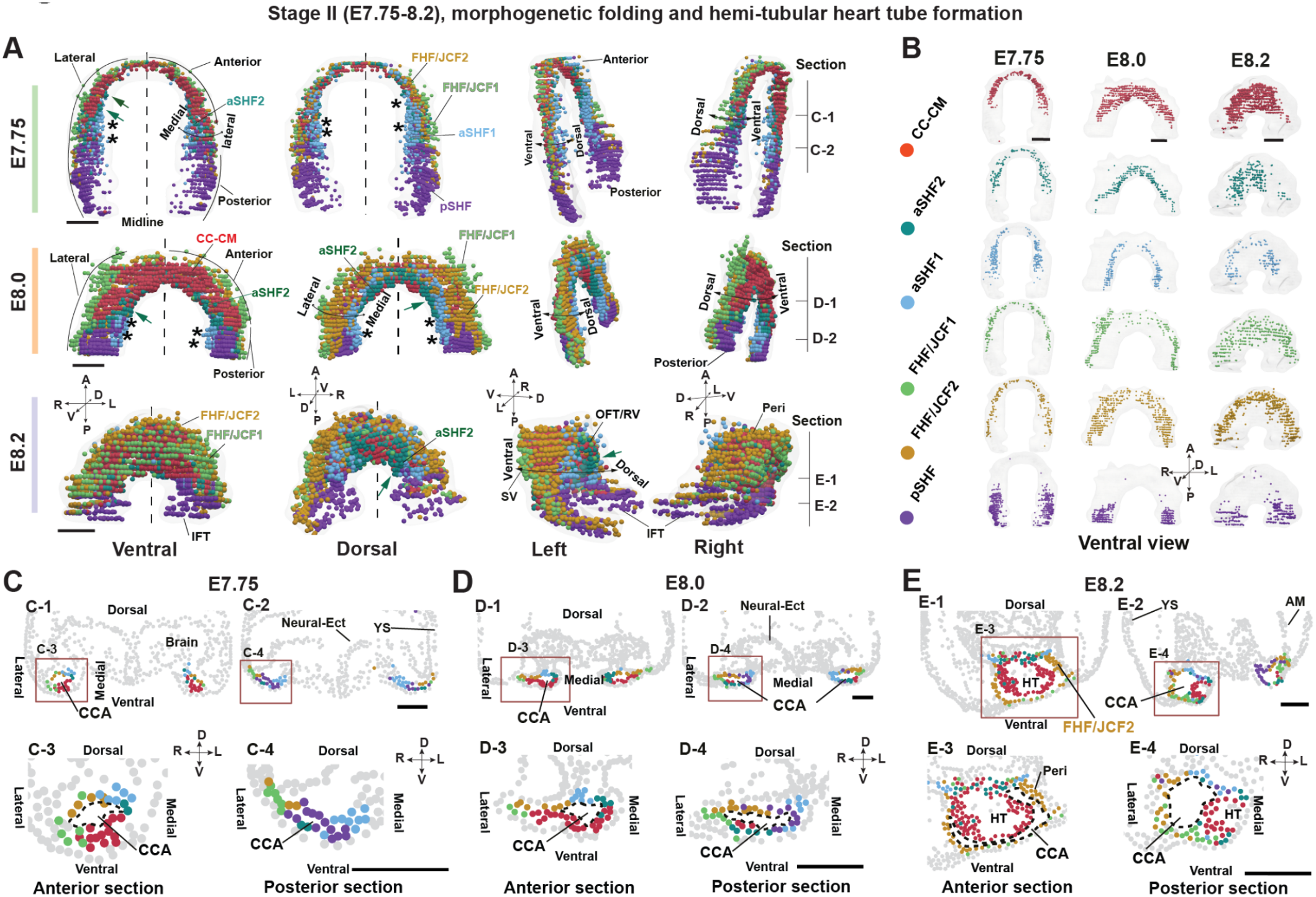
Spatiotemporal organization of cardiac progenitor cells during the cardiogenic mesoderm folding to nascent heart tube formation. (A) 3D MERFISH reconstructions of heart field progenitor subpopulations at E7.75, E8.0, and E8.2, shown in four orientations (ventral, dorsal, left, and right). Dark green arrowheads indicate aSHF2; asterisks indicate aSHF1. Dashed lines mark the embryonic midline separating left (L) and right (R) sides. Scale bar, 100 µm. (B) Spatial mapping of individual heart field progenitor subpopulations onto ventral views of reconstructed 3D MERFISH cardiogenic mesoderm at E7.75, E8.0, and E8.2. Scale bar, 100 µm. (C-E) Spatial mapping of each heart field progenitor subpopulation onto transverse embryo sections at E7.75 (C), E8.0 (D), and E8.2 (E), corresponding to the section planes indicated in (A). For each stage, both anterior (left panel) and posterior (right panel) sections are shown; surrounding non-cardiogenic mesoderm cells are shown in light gray. Boxed regions are shown at higher magnification in the bottom panels. Dashed outlines indicate the cardiac cavity lumen. Scale bar, 100 µm. Orientation: A (anterior), P (posterior), D (dorsal), V (ventral), L (left), R (right). AM, amnion; aSHF, anterior second heart field; CC, cardiac crescent; CCA, cardiac cavity; CC-CM, cardiac crescent cardiomyocytes; FHF/JCF, first heart field/juxta-cardiac field; HT, heart tube; IFT, inflow tract; Neural-Ect, neural ectoderm; OFT/RV, outflow tract/right ventricle; pSHF, posterior second heart field; Peri, pericardium; SV, sinus venosus; YS, yolk sac.

Notably, CC-CM cells exhibited increased expression of differentiated CM markers such as *Myh7*, suggesting that these cell populations may represent some of the earliest progenitors to differentiate into cardiomyocytes, which contribute to the developing heart tube (**Figure 3A, B,** red cells; **Figure S8E, F**). In particular, they resided anteroventrally in the cardiogenic mesoderm region at E7.75-8.0 and relocated to the central portion of the forming hemi-tubular heart tube by E8.2 (**Figure 3A, B**) where the early ventricular myocardium (vCM) develops^8^. On the other hand, aSHF1, aSHF2, pSHF, FHF/JCF1, FHF/JCF2 cells, which exhibited lower cardiomyocyte differentiation markers but higher levels of cardiac progenitor genes compared to CC-CM cells (**Figure S8E, F**), were positioned peripherally around the centrally-located CC-CM subpopulation within the cardiogenic mesoderm region at E7.75 (**Figure 3A, B**). The aSHF2 population, which expressed anterior second heart field markers such as *Wnt5a* and *Slit3* (**Figure 3A; Figure S8E, F**), was located anteriorly on the medial side of the cardiogenic mesoderm region and dorsally adjacent to the CC-CM cells at E7.75-8.0 (**Figure 3A, B**, dark green arrow). By E8.2, these cells occupied dorsoanterior positions within the forming heart tube, corresponding to regions that give rise to the outflow tract and right ventricle (OFT/RV) (**Figure 3A, B**, dark green arrow). aSHF1 cells, which expressed *Fgf8*, *Foxc1*, and *Tbx1* (**Figure 3A; Figure S8E, F**) resided in the medial-dorsal portion of the arch-like region and posteriorly adjacent to the aSHF2-containing region between E7.75-8.2 (**Figure 3A, B**, blue cells, asterisk). In contrast, pSHF progenitors marked by *Aldh1a2*, *Foxf1*, and *Arg1* (**Figure S8E, F**) were localized to the most posterior regions of the arch-like cardiogenic mesoderm and the forming heart tube between E7.75-8.2, corresponding to regions that contribute to the inflow tract (IFT) and atrial myocardium (**Figure 3A, B**, purple cells). On the other hand, both FHF/JCF1 and FHF/JCF2 progenitors, which expressed the known FHF/JCF markers *Hand1* and *Mab21l2* (**Figure S8E, F**)^6,8^, were positioned in the dorsolateral cardiogenic mesoderm (**Figure 3A, B**) at E7.75-8.0. In particular, FHF/JCF1 progenitors were located lateral to the CC-CM cells (**Figure 3A, B**, light green cells), whereas FHF/JCF2 progenitors were positioned dorsal to and overlying the CC-CM cells (**Figure 3A, B**, dark yellow cells). By early E8.2, these two progenitor populations shifted to the lateral and ventral surface of the forming heart tube, where the sinus venosus (SV) and pericardium (Peri) formed (**Figure 3A, B**). Consistent with these findings, *Hand1* and *Mab21l2* expression levels were higher in FHF/JCF1 progenitors than FHF/JCF2 progenitors, whereas FHF/JCF2 progenitors specifically expressed the pericardial and mesenchymal genes *Twist1* and *Msx2* (**Figure 3A; Figure S8E**, **F**)^6,8^.

To visualize the internal architecture of the cardiogenic mesoderm region and gain insight into how these progenitors organize to transform the arch-like cardiogenic mesoderm to the hemi-tubular heart tube during early heart development, we analyzed their spatial distribution across transverse sections from E7.75 to E8.2 embryos (**Figure 3C**-**E**). These analyses revealed that a cavity-like structure (Cardiac cavity, CCA) outlined by CC-CM, FHF/JCF1/2, aSHF1/2, and pSHF progenitors formed within the cardiogenic mesoderm region by E7.75 (**Figure 3C**-**E**, dashed line). Specifically, in the anterior section of the arch-like cardiogenic mesoderm, the CC-CM cells were located ventrally, whereas SHF subpopulations were observed more dorsomedially within the CCA at E7.75-8.0 (**Figure 3C, D, C**-**3 and D**-**3**). The aSHF2 cells were positioned more medially within the cardiac cavity and located dorsally adjacent to CC-CM-containing regions and ventrally contiguous with aSHF1-associated domains (**Figure 3C, D, C**-**3 and D**-**3**). On the other hand, FHF/JCF1 cells resided at the lateral regions of the cardiac cavity, bordering CC-CM cells laterally, whereas FHF/JCF2 cells were positioned dorsal to the CC-CM cells between E7.75-8.0. Enclosing the dorsal portion of the cavity, FHF/JCF2 were laterally adjacent to aSHF1 cells. However, in the posterior region of the cardiogenic mesoderm where pSHF cells predominated but few or no CC-CM cells were present, FHF/JCF1, FHF/JCF2, and aSHF1 cells remained localized to the lateral, dorsal, and medial regions of the smaller CCA, respectively (**Figure 3C, D, C**-**4, D**-**4**). On the other hand, pSHF cells appeared to intermingle with the aSHF1 and aSHF2 populations. These findings are consistent with reports that the posterior portion of the cardiogenic mesoderm is less developmentally mature than the anterior regions^43^, and that aSHF and pSHF lineages have not completely separated within this region. By early E8.2, within the anterior regions of the late cardiogenic mesoderm, the CC-CM population formed the nascent cardiomyocyte heart tube, which was encapsulated by FHF/JCF1 and FHF/JCF2 cells (**Figure 3E, E**-**1, E**-**3**). In contrast, the posterior region of the late cardiogenic mesoderm retained residual CCA structures suggesting delayed maturation relative to the anterior region (**Figure 3E, E**-**2, E**-**4**, dashed line indicate CCA). Overall, our combined 2D and 3D spatial transcriptomic analyses of the cardiogenic mesoderm region and nascent heart tube revealed substantial reorganization of cardiac progenitors during the transition from the arch-like cardiogenic mesoderm to the nascent heart tube.

### Heart field progenitor lineages organize spatially to form and loop the linear heart tube between E8.25 and E8.75

The newly formed heart tube undergoes dorsal closure and coordinated elongation at both the anterior and posterior poles between E8.25 and E8.75. These morphological events establish the inflow and outflow tracts and delineate the atrioventricular canal (AVC), resulting in a fully enclosed linear heart tube that begins looping to form nascent cardiac chambers by E8.5-8.75^17,44^. To explore how developing heart field progenitor lineages may reorganize to form and loop the nascent heart tube, we mapped their spatial transitions during these morphological events between E8.25 and E8.75. To this end, we initially analyzed the cell composition of the nascent heart tube and discovered six cardiomyocyte subpopulations (vCM1, vCM2, aCM1, aCM2, OFT-CM1 and SV-CM1) and three heart field progenitor subpopulations (FHF/JCF, aSHF and pSHF) (**Figure 4A**-**D****; Figure S9A**-**C**). The six cardiomyocyte subpopulations, all broadly expressing canonical cardiomyocyte markers such as *Ttn* and *Myh7*, comprised the majority of the heart tube and localized to spatially distinct domains. vCM1 and vCM2 subpopulations, which displayed the highest levels of *Myh7* and differential enrichment of *Nppa*, *Bmp10*, *Cck*, and *Ntn1* (**Figure S9B**, **C**), spatially mapped to the middle and ventral regions of the heart tube (**Figure 4A**, maroon and pink cells, respectively). This spatial pattern is aligned with previously described regions of primitive ventricular chamber formation^45,46^ and suggest that vCM1 and vCM2 represent two early-differentiated ventricular cardiomyocyte subpopulations. The OFT-CM1 subpopulation marked by elevated *Mtus2* and *Nrp2* (**Figure S9B**, **C**), the latter a known aSHF marker^47^, was localized to the anterior portion of the heart tube and dorsally contiguous with vCM1, corresponding to the site of OFT development (**Figure 4A**-**D**, blue cells). On other hand, the aCM2 subpopulation, which expressed *Adm* and *Stard10* (**Figure S9B**, **C**), formed bilateral tube-like structures in the the posterior regions of the developing heart (**Figure 4A**-**D**, purple cells), whereas the aCM1 subpopulation, which co-expressed AVC and atrial cardiomyocyte genes *Tbx2*, *Tbx3* and *Kcnq5* (**Figure S9B**, **C**)^48^, was located at the junction between the left and right lateral domains of the inflow tract and the primitive ventricle that contained vCM1/2 (**Figure 4A**-**D**, yellow cells). Finally, the SV-CM1 subpopulation, which expressed *Shox2* and *Hcn4* (**Figure S9B**, **C**), was positioned on the posteroventral side of the heart tube and linked to the aCM1 (**Figure 4A**-**D**, light green cells). The three cardiac progenitor cell subpopulations were positioned around the developing tube in distinct spatial orientations (**Figure 4A**-**D**). Specifically, FHF/JCF progenitors (**Figure 4A**-**D**, dark green) were positioned along the posteroventral sides of the heart tube and connected to the emerging SV-CM1 population. In contrast, the aSHF and pSHF progenitors resided on the dorsal–anterior and dorsal–posterior regions, respectively (**Figure 4A**-**D**, orange and light purple), where they established dorsal connections not only with the OFT-CM1 and aCM2, but also with each other.

**Figure 4.**
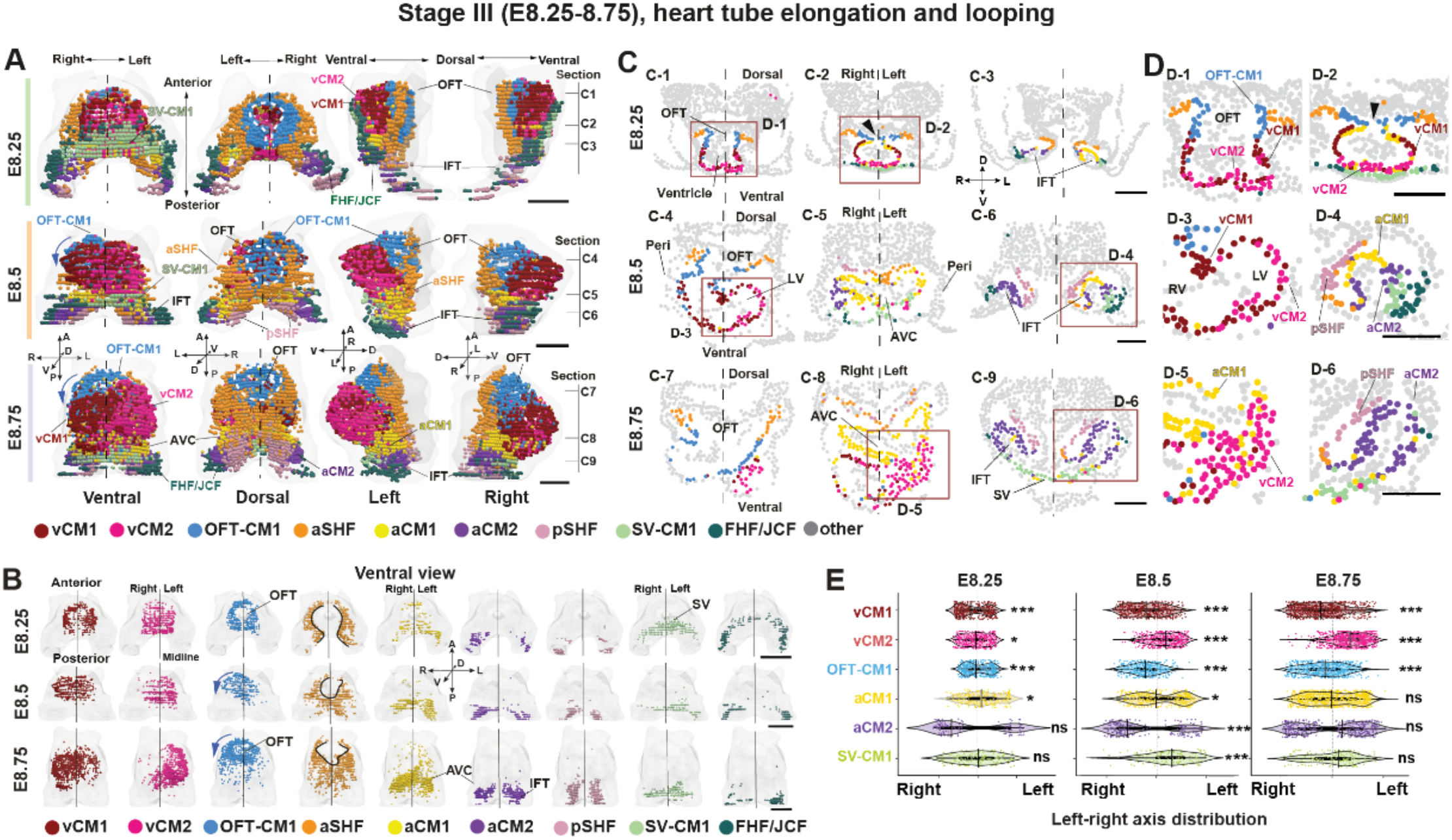
Dynamic remodeling of cardiac subpopulations during heart tube elongation, looping. (A) Identified cardiac subpopulations were spatially mapped onto whole-mount 3D MERFISH reconstructions of hearts at E8.25, E8.5, and E8.75. Four views (ventral, dorsal, left, and right) are shown. Black dashed lines indicate the midline separating the left and right sides of the embryo. Cells are colored according to cardiac identity. Blue arrows indicate the orientation of OFT-CM1. White dashed lines indicate OFT tube closure along the dorsal side of the heart. Scale bar, 100 μm. (B) Individual developmental cardiac subpopulations were spatially mapped onto ventral view 3D MERFISH heart reconstructions of 8.25, E8.5, and E8.75. Blue arrows in OFT-CM1 indicate their rightward orientation. Solid curved black lines in aSHF highlight the progressive fusion of left and right aSHF along the dorsal midline of the heart. Scale bar, 100 μm. (C, D) Developmental cardiac subpopulations were spatially mapped onto transverse sections of MERFISH-profiled hearts at E8.25, E8.5, and E8.75, with corresponding section planes highlighted in the right panels of (A). Dashed lines indicate the midline separating the left and right sides of the embryo. Boxed regions in (C) are shown at higher magnification in (D), and arrowheads (C-2, D-2) indicate unfused OFT-CM1 cells along the dorsal midline of the heart tube. Scale bar, 100 μm. The same color scheme is used in (A-D). (E) Violin plots showing developmental cardiac subpopulation distributions along the left–right axis from E8.25 to E8.75. The short black line inside each violin plot indicates the average distribution of cell populations. Statistical significance was assessed by Wilcoxon signed rank tests. Asterisks indicate *\* p < 0.05, *** p < 0.001*; ns, not significant. Orientation: A, anterior; P, posterior; D, dorsal; V, ventral; L, left; R, right. AVC, atrioventricular canal; HT, heart tube; IFT, inflow tract; Peri, pericardium; V, ventricle; aSHF, anterior second heart field; pSHF, posterior second heart field; FHF/JCF, first heart field/juxta-cardiac field; aCM, atrial cardiomyocytes; vCM, ventricular cardiomyocytes; OFT-CM, outflow tract cardiomyocytes; SV, sinus venosus; SV-CM, sinus venosus cardiomyocytes.

Looping of the primitive heart tube is essential for cardiac chamber formation and is initiated by its asymmetric growth and bending^49^, but how specific developmental cardiac cell populations organize to drive this process remains to be fully defined. Although our MERFISH analysis at E8.25 did not reveal detectable left-right asymmetry in the developing heart tube, we observed that vCM1 cells, which were initially positioned dorsal to vCM2 at E8.25, had relocated by E8.5-8.75 to the right side of the primitive ventricle chamber, while vCM2 cells shifted to the left (**Figure 4A**, **B**, **E**). Furthermore, the OFT-CM1 population, which originated from the anterior and dorsal regions of the heart tube at E8.25 reorganized to dorsally form an enclosed circular tract that exhibited a rightward displacement by E8.5 (**Figure 4A**, white dash line; **B**, blue curved arrow; **E**). This morphogenetic event resulted in the formation of a circularized OFT tract that connects to the right-sided primitive ventricle of the heart tube, establishing continuity with the vCM1-containing region (**Figure 4A**-**C**). In contrast, heart field progenitors, including aSHF and pSHF, continued to display symmetric patterning from E8.25 to E8.75 (**Figure 4B**).

### Cardiac cell population reorganization underlying four-chamber heart formation

After E8.75, the heart tube continues to undergo morphogenetic looping and folding to create the four-chambered heart between E9.5 and E12.5. During this period, the developing heart acquired distinct left and right atrial and ventricular domains, which are separated by junctional non-chambered structures such as the AVC and interventricular septum (IVS), rendering the four-chamber architecture morphologically apparent^50^. Thus, to investigate how these structures form, we focused on the spatial organization and transition of cardiomyocyte populations since they are the primary cardiac cell population forming the heart at this stage. To this end, we spatially mapped and analyzed eight distinct CM subpopulations from E9.5 to E12.5 including OFT-CM2 (*Tnc+*), SV-CM2 (*Shox2+*), aCM3 (*Tbx2+*, *Tbx3+*), aCM4 (*Gja5+*, *Cacna2d2+*, *Stard10+*), aCM5 (*Osr1+*), vCM3 (*Hey2+, Ccdc80+*), vCM4 (*Hey2+, Hand1+, Ntn1*+), vCM5 ( *Nppa+*, *Bmp10+*, *Irx3+*) (**Figure 5A**-**D****; Figure S9D**-**F**).

**Figure 5.**
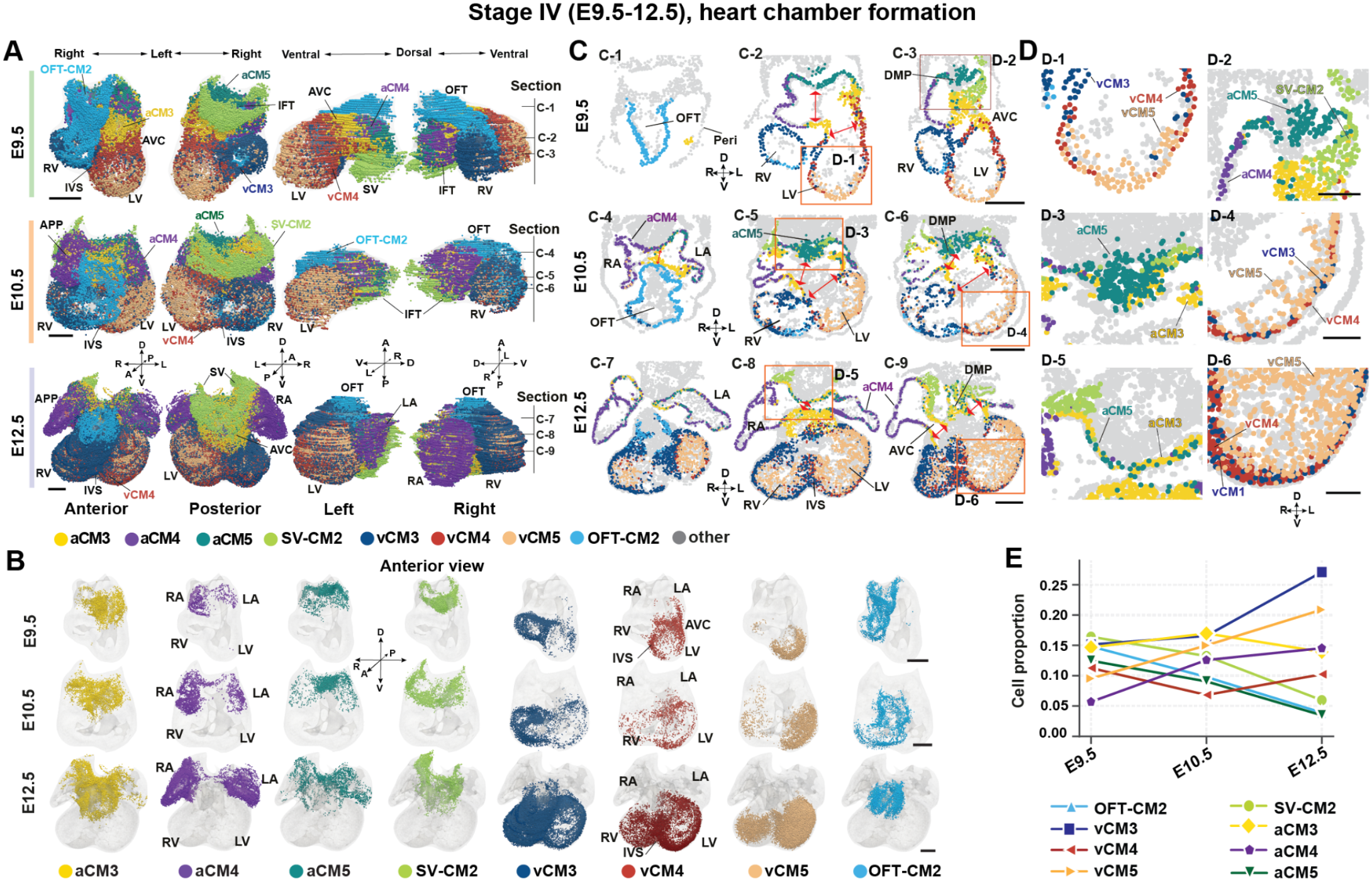
Dynamic remodeling of cardiac subpopulations during heart chamber formation. (A) Identified developmental cardiomyocyte subpopulations were spatially mapped onto whole-mount 3D MERFISH reconstructions at E9.5, E10.5, and E12.5. Four views (anterior, posterior, left, and right) are shown. Scale bar, 200 μm. (B) Individual developmental cardiac subpopulations were spatially mapped onto anterior view of 3D reconstructed MERFISH hearts. Scale bar, 200 μm. (C, D) Developmental cardiac subpopulations were spatially mapped onto transverse sections of MERFISH-profiled hearts at E9.5, E10.5, and E12.5, with corresponding section planes highlighted in the right panels of (A). The red double-headed arrow indicates the distance across the chamber lumen at prospective boundary-forming or closure regions. Boxed regions are shown at higher magnification in (D). Scale bar, 200 μm for (C) and 100 μm for (D). The same color scheme is used in (A-D). (E) Line plots show the proportions of each cardiac subpopulation across E9.5-12.5. Orientation: A, anterior; P, posterior; D, dorsal; V, ventral; L, left; R, right. APP, appendage; AVC, atrioventricular canal; DMP, dorsal mesenchymal protrusion; IFT, inflow tract; IVS, interventricular septum; LA, left atrium; LV, left ventricle; RA, right atrium; RV, right ventricle; aCM, atrial cardiomyocytes; vCM, ventricular cardiomyocytes; OFT-CM, outflow tract cardiomyocytes; SV, sinus venosus; SV-CM, sinus venosus cardiomyocytes.

In the dorsoposterior region of the developing heart, the atrial chambers and the sinus venosus were identified as distinct structures composed of SV-CM2, aCM3, aCM4 and aCM5. The SV-CM2 localized to the most dorsoposterior portion of the heart to create the sinus venosus which was connected posteriorly to the IFT and atrial chamber (**Figure 5A, B**, light green). Anterior to the sinus venosus, the aCM3, aCM4, and aCM5 subpopulations collectively formed the developing atrial chambers (**Figure 5A**, **B**, yellow cells). The aCM4 cells were bilaterally distributed, giving rise to the left and right atrial appendages (**Figure 5A**, **B**, purple cells). aCM3 occupied a central position at the junction of the left and right atrial appendages and the ventricles (**Figure 5A**-**C**, yellow cells). aCM5 localized to the dorsal aspect of the heart to form the dorsal mesenchymal protrusion (DMP), which maintained connections with both aCM4 and aCM3 populations and linked the heart to the body wall (**Figure 5A**-**D****, C**-**3, C**-**5**, dark green cells). The most prominent morphological change in the atrial region was the progressive emergence and separation of the bilateral atrial appendage into distinct left and right atrial chambers. Consistent with these structural changes, the relative proportions of these atrial cardiomyocyte subpopulations exhibited distinct growth rates (**Figure 5E**). aCM4 displayed a marked increase from E9.5 and E12.5 (**Figure 5E**), consistent with the rapid expansion of the atrial appendage chambers^50^. Notably, between E9.5 and E10.5, the aCM4 subpopulation was enriched on the right side of the developing heart indicating asymmetric development of the left and right atria (**Figure 5B**). In contrast, the proportion of aCM5 markedly declined during this period, accompanied by their gradual dispersal and intermixing with neighboring aCM3 after E10.5 (**Figure 5C**-**E**, **D**-**3**, **D**-**5**). This dynamic transition is consistent with the reported role of DMP in atrial septation and atrioventricular canal remodeling^51,52^. Similarly, aCM3 decreased in relative proportion after E10.5 (**Figure 5E**). The coordinated reduction of aCM3 and aCM5 subpopulations coincided with the separation of the left and right atrial chambers and the formation of a narrowed conduit connecting the chambers (**Figure 5C**-**2**, -**5**, -**6**, -**8**, -**9**; red double-headed arrows), highlighting their roles in boundary remodeling during atrial chamber maturation.

In contrast, the ventricles localized to the ventroanterior region of the developing heart and comprised three ventricular cardiomyocyte subpopulations (vCM3, vCM4 and vCM5). While these vCM subpopulations were distributed across both the left and right ventricles from E9.5 to E12.5, they exhibited distinct spatial distribution patterns not only between the left and right ventricles but also across the inner and outer layers of the ventricular wall (**Figure 5A**-**D**), which were primarily populated by trabecular and compact ventricular cardiomyocytes, respectively. In particular, vCM3 cells were mainly enriched in the right ventricle and the intraventricular septum (IVS) (**Figure 5A**, **B**, dark blue cells), whereas vCM4 cells primarily localized to the dorsal portion of the left ventricle adjacent to the IVS and AVC (**Figure 5A**, **B**, dark red cells). However, both vCM3 and vCM4 subpopulations exhibited gradient-like distributions extending from their respective domains, converging toward and collectively contributing to the ventral region of the left ventricle (**Figure 5C**-**D**). Consistent with these findings, the proportion of vCM3 cells increased markedly from E9.5 to E12.5 (**Figure 5E**), coinciding with rapid growth of the right ventricle and its extension toward the left ventricle. This observation is consistent with previous studies showing that right ventricular growth and ventricular compaction become more pronounced during this period^52^. On the other hand, vCM5 were initially restricted to the left ventricle at E9.5 but gradually expanded to the right ventricle by E12.5 (**Figure 5A**-**D**, tan cells). Correspondingly, their proportion increased steadily from E9.5 to E12.5 (**Figure 5E**). Finally, the OFT-CM2 cells, which formed the outflow tract, localized to the dorsoanterior aspect of the heart, overlying the atria anteriorly and connecting to the right ventricle (**Figure 5A**, **B**, light blue cells). Their proportion declined markedly between E9.5 and E12.5 (**Figure 5E**), consistent with reported OFT regression and reduced proliferation during this developmental interval^50^. Overall, these dynamic shifts in the abundance of these ventricular cardiomyocyte populations likely underlie the rapid growth and expansion of the ventricular chambers, and contribute to the progressive morphogenesis and separation of the cardiac chambers. Together, these data establish a comprehensive and dynamic 3D cardiac cell atlas that captures the spatial and temporal complexity of cardiac cell populations and delineates lineage transitions during four chamber heart formation.

### Integrative spatial transcriptomic and morphometric vector field analysis reveal molecular drivers of cardiogenic mesoderm folding

The 4D cardiac cell atlas enables us to examine how the cardiogenic mesoderm folds and the heart tube loops by comparing three-dimensional tissue architecture across developmental stages. Cardiogenic mesoderm folding, an early step in heart tube formation, was described more than six decades ago, yet how distinct cardiac cell populations move during this process remains unclear^53^. To understand the morphometric cellular movements/migrations during the folding of the cardiogenic mesoderm into the nascent heart tube, we used the morphometric vector field analyses originally introduced in Qiu et al. 2024^23^, to predict the cellular movement trajectories of developmental cardiac cell populations between E7.75 and E8.25 by analyzing their relative cell positional changes across time. Using molecular holograms of the heart captured at multiple time points, we initially aligned cell populations across sequential developmental stages. This alignment accounts for both the spatial positions of cells and their transcriptional similarities, using optimal transport via the fused Gromov-Wasserstein distance. Spateo then reconstructs an analytical vector field of cell migration, from which we can infer how cell positions shift between stages and identify the driver genes underlying specific morphogenetic processes including migration velocity, acceleration, divergence and curl^23,54^ (**Figure 6A**). From these analyses, we observed a general ventromedial cell migration (**Figure 6B**, black solid arrow) across most of the arch-like cardiogenic mesoderm, which coincided with the process of folding the cardiogenic mesoderm to initiate heart tube formation^16,55–57^. This cell migration pattern exhibited a regional gradient along the lateral-medial axis of the arch-like cardiogenic mesoderm, corresponding to the spatial distribution of distinct heart field progenitor subpopulations (**Figure 6B**). For instance, cell subpopulations positioned along the outer dorsolateral regions of the cardiogenic mesoderm, spanning anteriorly to posteriorly and predominantly comprising FHF/JCF subpopulations (green arrows in **Figure 6B**), displayed pronounced ventromedial migratory trajectories. In contrast, cell subpopulations residing on the inner anteromedial aspect, largely composed of aSHF subpopulations (blue arrows in **Figure 6B)**, showed more restricted ventromedial displacement (**Figure 6B**). However, cell subpopulations located in the inner posteromedial aspect of the arch-like cardiogenic mesoderm, which mainly were pSHF, migrated anterodorsally (**Figure 6B**, dashed arrow). Overall, these predicted developmental cardiac migration patterns are consistent with the proposed morphogenetic movements of cardiac progenitors, which folds the cardiogenic mesoderm to form the hemi-tubular heart tube, as described in past studies^16,55,56^.

**Figure 6.**
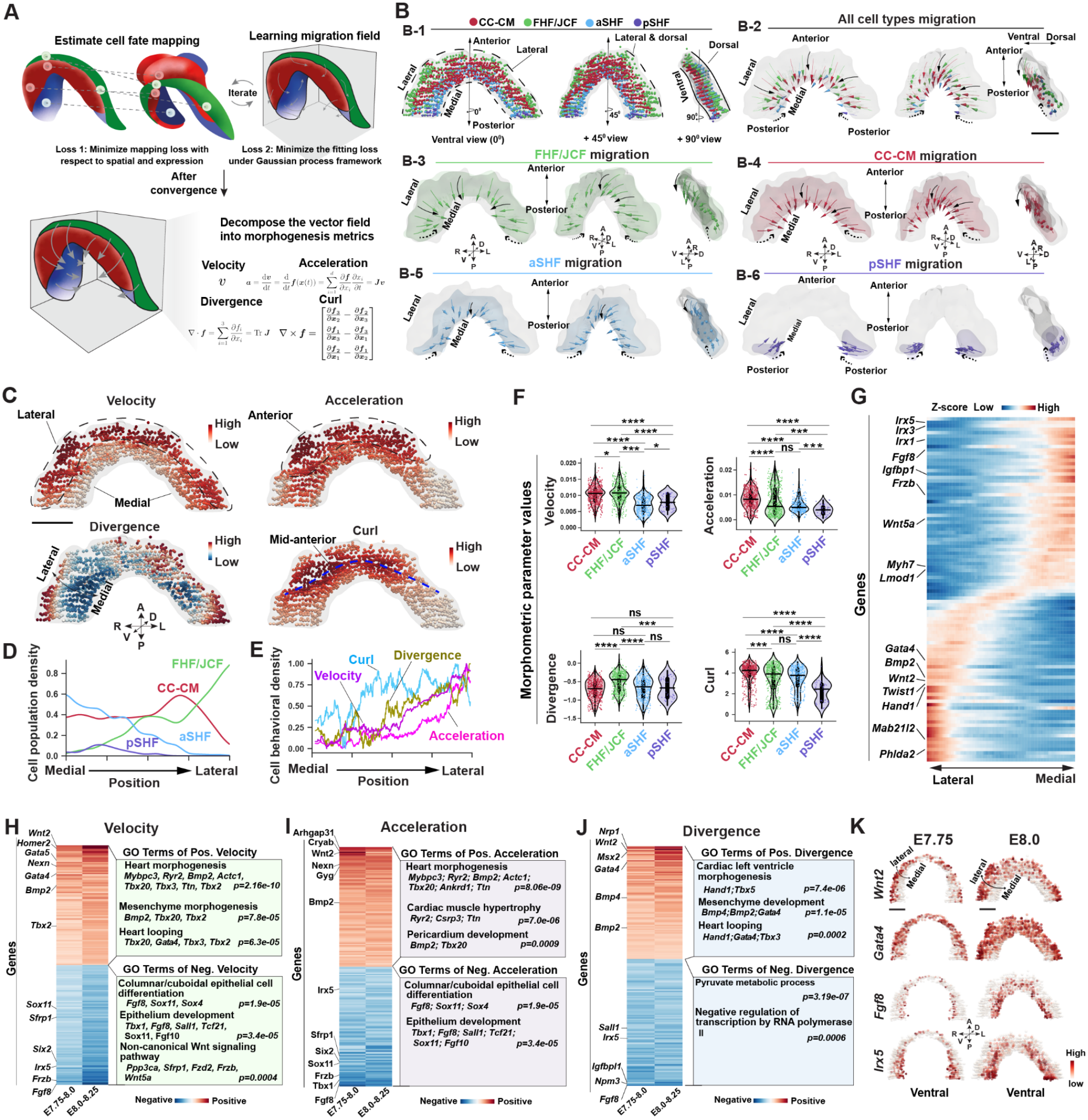
Morphogenic vector field analysis reveals the molecular mechanisms underlying cardiogenic mesoderm folding. (A) Schematic of the workflow analysis (E8.0-8.25) showing how cell movement can be predicted and how the geometric properties of the migration field are quantified to identify downstream associations between genes and cell morphogenesis. (B) Vector plots depict predicted migration trajectories of heart field progenitor populations within the arch-like cardiogenic mesoderm. Plots were generated by mapping E8.0 cells to their predicted positions at E8.25 using 3D MERFISH reconstructions. Three views are shown: ventral, 45°-rotated, and lateral (90°-rotated) orientations. B-1 displays cell population identity information in the cardiogenic mesoderm, with each heart field progenitor labeled in a distinct color. B-2 shows the predicted overall migration patterns of the four heart field progenitor populations in their corresponding colors. B-3 to B-6 illustrate the migration patterns of individual heart field progenitor populations, with curved arrows indicating two distinct migration patterns (black solid arrows and black dashed arrows). Trajectories were generated by integrating the learned migration vector field in 3D space, with arrowheads indicating the direction of cell movement. Scale bars, 100 μm (C) Ventral views of spatial maps showing the value of the velocity, acceleration, divergence, and curl in the E8.0 cardiogenic mesoderm. Color scales indicate the magnitude of each parameter, and dashed lines highlight selected regions. Scale bars, 100 μm. (D) Density plots show the distribution of each heart field progenitor population along the lateral-medial axis (x-axis) at E8.0, based on the digitized coordinates from Figure S10A. Cell population density is shown on the y-axis; colors represent distinct heart field progenitors. (E) The density plot shows velocity, acceleration, divergence, and curl (y-axis) along the lateral-medial axis (x-axis) of the E8.0 cardiogenic mesoderm; lines are colored by parameter. (F) Violin plots show the migration velocity, acceleration, curl and divergence cell behaviors across the four heart field progenitor populations (CC-CM, FHF/JCF, aSHF, pSHF) at E8.0. Statistical significance was assessed by Wilcoxon rank-sum tests. Asterisks indicate *\* p < 0.05, ** p < 0.01, *** p < 0.001, **** p < 0.0001*; ns, not significant. (G) Heatmap shows the genes with differential expression gradients along the lateral-medial axis of the E8.0 cardiogenic mesoderm. Gene expression levels are shown as row-wise Z-scores, with blue indicating low expression and red indicating high expression. Genes are ordered according to the position of their maximum expression along the lateral-medial axis. (H-J) Heatmaps show genes correlated with velocity (H), acceleration (I), and divergence (J) across the E7.75-to-E8.0 and E8.0-to-E8.25 mapping trajectories. Only genes consistently correlated across both trajectories are displayed. Red and blue indicate positive and negative correlation, respectively. GO enrichment analysis of velocity-, acceleration-, and divergence -associated genes is shown on the right. (K) Spatial expression plots show temporal expression dynamics of specific genes (*Wnt2, Gata4, Fgf8, Irx5*) across two developmental time points (E7.75, E8.0) in the 3D cardiogenic mesoderm. Scale bars, 100 μm. Orientation: A (anterior), P (posterior), D (dorsal), V (ventral), L (left), R (right).

We next delineated the dynamic cell migration/movement of these cardiac progenitors between E7.75 and E8.25 with morphometric vector field differential geometry analyses (**Figure 6C**) to quantify various morphometric parameters, including migration velocity, acceleration, divergence and curl as previously described^23,54^. Specifically, cell velocity and acceleration reflect cell migratory speed and changes in speed, respectively; cell divergence indicates tissue volume expansion or shrinkage; and curl captures local tissue rotational components of tissue deformation. Cardiac cell populations within the lateral and anterior portions (**Figure 6C**, black dashed-line) of the cardiogenic mesoderm cells including FHF/JCF and CC-CM exhibited significantly higher velocity and acceleration than cell populations in the inner medial regions of the cardiogenic mesoderm such as SHF subpopulations (**Figure 6C**-**F****; Figure S10A**). These findings were consistent with prior models proposing that the anterior and lateral cardiogenic mesoderm folds ventro-medially to initiate heart tube formation^55,56^. Furthermore, divergence was also highest in the lateral cardiogenic mesoderm region, suggesting that FHF/JCF progenitor cells in this region may undergo dispersive movements and drive local tissue volume expansion during cardiogenic mesoderm folding to initiate hemi-tubular structure formation (**Figure 6C**-**F****; Figure S10A**). Finally, the mid-anterior regions of the cardiogenic mesoderm, where CC-CM subpopulations were enriched, exhibited elevated curl values (**Figure 6B**-**1, 6C**-**F**). These regions coincided at the boundaries between areas of high- and low-velocity and acceleration (blue dashed line in **Figure 6C**).

To identify genes that may be involved in regulating these cell migration/movements, we investigated the gene expression dynamics along the lateral-medial axis, and correlated this spatial gene expression with morphometric parameters across the cardiogenic mesoderm between E7.75 and E8.25 (**Figure 6G**-**K****; Figure S10A**). Corresponding with the lateral-to-medial migration patterns of heart field progenitors that mediate the folding of the cardiogenic mesoderm into a heart tube, we identified genes whose expression levels were distributed along a gradient across this cardiogenic mesoderm axis (**Figure 6G; Figure S10A**; **Table S7**). Notably, we observed that distinct sets of differentially expressed genes were predominantly enriched at the medial and lateral regions, which exhibited specific migratory behaviors of SHF and FHF/JCF-related cell populations, respectively (**Figure 6C**-**G****; Figure S10A)**. In particular, genes differentially enriched in the lateral cardiogenic mesoderm included FHF/JCF marker genes, such as *Mab21l2*, *Hand1,* and *Wnt2*^6,8^, whereas genes preferentially expressed in the medial cardiogenic mesoderm, comprised SHF-related genes *Wnt5a, Fgf8, Irx3, Irx5* and *Igfbp1*^8,58,59^ (**Figure 6G**). Using a generalized linear model (GLM) to correlate gene expression to specific cell migratory parameters^23,54^, we further identified genes whose expression positively and negatively correlated with these cell migratory parameters including velocity, acceleration and divergence, which collectively regulated heart field progenitor migration during cardiogenic mesoderm folding at both E7.75-8.0 and E8.0-8.25 (**Figure 6H**-**J**; **Table S8**). While these gene sets were largely distinct, we identified a subset of overlapping genes displaying graded expression along the lateral-medial axis of the cardiogenic mesoderm whose distribution spatially corresponded with region-specific patterns of each cell’s morphometric behavior (**Figure 6G**-**K****; Figure S10B**-**D**; **Table S8**). For instance, we observed that *Wnt2* was positively correlated with velocity, acceleration and divergence and was expressed in the outer lateral cardiogenic mesoderm where these cell morphometric parameters were elevated (**Figure 6C, H**-**K; Figure S10B**).

### 3D MERFISH reveals disrupted cell organization in genetically perturbed cardiac mutants

To determine how genetic perturbations alter the cellular organization of the developing heart, we also analyzed 3D MERFISH reconstructions of *β-catenin* conditional knockout (CKO; *Mesp1-Cre; β-catenin f/f*) and *Gata4/6* compound mutants (*Mesp1-Cre;Gata4 f/f;Gata6 f/+*) at E8.75, during heart tube looping, and *Mab21l2* knockout (KO) hearts at E9.5, as the cardiac chambers begin to emerge. These genes have been shown to play different important roles during early heart development^32,60,61,62^.

To determine how loss of β-catenin, a central mediator of canonical Wnt signaling, affects cardiac cell composition and spatial organization during heart tube formation, we first compared 3D MERFISH cellular atlases of E8.75 control and *β-catenin* CKO embryos (**Figure 7**). Cell composition analysis revealed substantial reallocation of multiple cardiac lineages in *β-catenin* CKO embryos relative to controls. Specifically, vCM1/2, SV-CM1, and OFT-CM1 subpopulations were expanded, whereas FHF/JCF subpopulations were reduced (**Figure 7A, B**). Spatial analysis of these cardiac cell populations revealed extensive cellular disorganization that likely contributed to the structural defects of the *β-catenin* CKO including failure to form a closed heart tube (**Figure 7C, F**). *β-catenin* CKO hearts displayed a marked anterior displacement of SV-CM1 where most (red dashed lines in **Figure 7C, D**) failed to integrate into the aCM2 enriched posterior IFT region (blue dashed line in **Figure 7C**), indicating impaired posterior incorporation into the developing heart tube. In addition to these anterior -posterior organization defects, we also detected abnormalities in the left-right patterning of these cardiac cell types. Specifically, control embryos exhibited a left-right asymmetry of vCM1 and vCM2 populations within the looped heart tube, whereas these cell populations adopted a centrally symmetric arrangement in CKO embryos (**Figure 7C**, **E**). Furthermore, while OFT-CM1 normally converge at the midline to form the outflow tract and exhibit rightward looping (**Figure 7C**, blue curved arrow) in control hearts, this convergence was absent in *β-catenin* CKO hearts, where cells remained bilaterally symmetrical along the left-right axis (**Figure 7C**, red asterisk).

**Figure 7.**
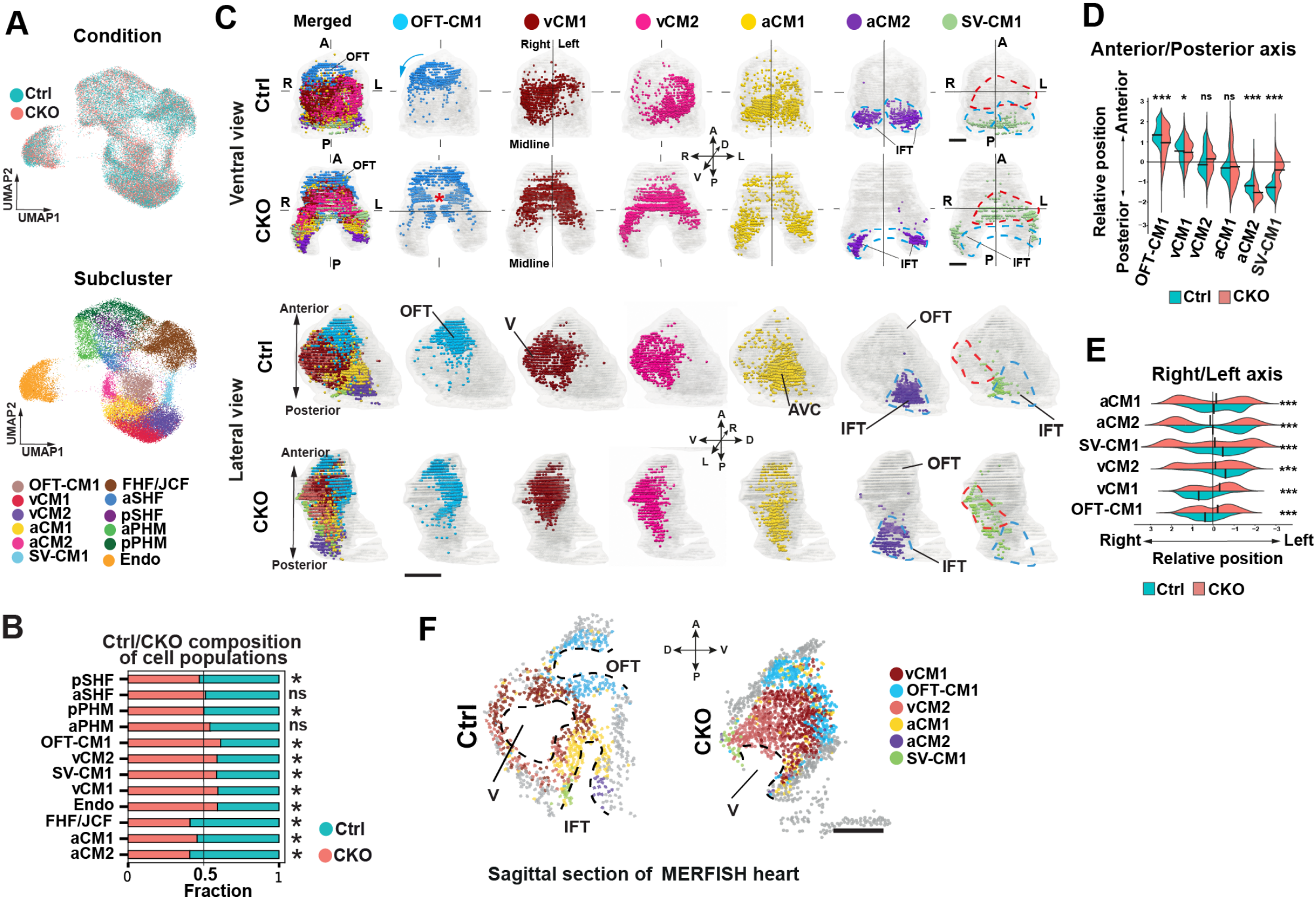
3D MERFISH shows β-catenin regulates cardiac cell organization. (A) UMAP visualization shows experimental conditions and cardiac cell subpopulations in MERFISH data from E8.75 control and *β-catenin* CKO embryos. (B) Bar plot showing changes in cell number percentages across cardiac subpopulations between control and *β-catenin* CKO embryos in the MERFISH dataset. Asterisks indicate *p < 0.01*; ns indicates not significant. Fisher’s exact test was used to assess the statistical significance of differences in cell numbers between conditions for this panel. (C) 3D MERFISH spatial reconstructions reveal altered spatial distribution and cell organization of cardiac subpopulations in *β-catenin* CKO embryos. The blue curved arrow in OFT-CM1 indicates the rightward orientation of the OFT-CM1 tube in the control heart. Red asterisks mark sites of failed OFT tube fusion in CKO heart. The central horizontal and vertical lines denote the left-right and anterior-posterior axes of the embryo, respectively, as well as the midlines of each axis. The blue dashed line outlines the IFT region containing aCM2 cells. The red dashed in SV-CM1 line highlights their failure to integrate posteriorly into the aCM2-enriched IFT region in CKO heart compared with control. Scale bar, 100 µm. (D, E) Split violin plots show quantification of anterior-posterior axis distribution (D) and left-right axis distribution (E) for each cardiac subpopulation between control and CKO hearts. The short black line inside each violin plot indicates the median. Statistical significance was assessed by Wilcoxon rank-sum tests. \**p < 0.05, **p < 0.01,***p < 0.001*; ns, not significant. Scale bar, 100 µm. (F) Sagittal sections of the reconstructed 3D hearts are shown. Scale bar: 100 μm. IFT, inflow tract; V, ventricle; aSHF, anterior second heart field; pSHF, posterior second heart field; FHF/JCF, first heart field/juxta-cardiac field; aCM, atrial cardiomyocytes; vCM, ventricular cardiomyocytes; OFT-CM, outflow tract cardiomyocytes; SV, sinus venosus; SV-CM, sinus venosus cardiomyocytes.

*Gata4* and *Gata6* have overlapping roles in early heart development^63–66^, but how these factors regulate the spatial organization of cardiac cell populations during heart tube formation remains poorly understood. Because heart tube defects were more pronounced in compound mutants than in either single conditional knockout, we used 3D MERFISH to compare E8.75 control hearts with compound mutant hearts lacking both *Gata4* alleles and one *Gata6* allele in the *Mesp1*-expressing mesodermal lineage (*Mesp1-Cre;Gata4 f/f;Gata6 f/+*). Heart tube morphology varied among compound mutants, with one of the two mutant embryos exhibiting a straight heart tube and a pronounced loss of left-right asymmetry (**Figure S11A**, mutant 1). Across all compound mutants examined, the bilateral organization of the inflow tract (IFT) observed in controls was absent (**Figure S11A**). Cell composition analysis revealed reduced representation of aCM1, aCM2, and SV-CM populations, alongside an increased representation of OFT-CM1 (**Figure S11B**). Together, the loss of bilateral IFT organization and the reduced representation of inflow-associated cardiomyocytes implicate *Gata4* and *Gata6* in patterning the developing inflow tract.

*Mab21l2* expression marks JCF/FHF progenitors beginning at E7.75, and lineage tracing shows that these progenitors contribute to the proepicardium, SV-CMs, AVC-CMs, and a subset of left ventricular cardiomyocytes^6,8^. To investigate the role of *Mab21l2* in heart development, we generated a loss-of-function allele by inserting *CreERT2* at the endogenous *Mab21l2* translation start site, replacing the *Mab21l2* coding sequence. Comparison of 3D MERFISH reconstructions of E9.5 wild-type and *Mab21l2* knockout (*Mab21l2 CreERT2/CreERT2*) hearts revealed a marked loss of the proepicardium in knockout hearts (**Figure S11C**), consistent with previous findings^62^. The tissue adjacent to the posterior end of the inflow tract, where the proepicardium normally forms, was also smaller in knockout hearts (**Figure S11C**). Finally, while vCM4 cells were concentrated on the left ventricular side of the LV-AVC boundary, with few cells in the AVC in wild-type hearts, the vCM4 distribution extended farther into the AVC in *Mab21l2* knockout hearts (**Figure S11C**, dash line). In line with these observations, cell composition analysis also showed markedly reduced proepicardial cells and sinus venosus cardiomyocytes, accompanied by increased ventricular cardiomyocytes (**Figure S11D**). These findings show that loss of *Mab21l2* alters cardiomyocyte composition and spatial organization and raises the possibility that it affects fate allocation among JCF-derived populations.

Together, 3D MERFISH revealed distinct defects in cardiac cell composition and spatial organization across the three mutant genotypes. *β-catenin* loss reduced FHF/JCF representation and disrupted anterior-posterior and left-right patterning of the heart tube. *Gata4/Gata6* compound mutants consistently lacked bilateral inflow tract organization despite variable heart tube morphology. Finally, *Mab21l2* loss of function reduced proepicardial and SV-CM populations and extended the vCM4 distribution into the AVC.

## Discussion

The vertebrate heart is among the first organs to form during embryogenesis, yet the spatiotemporal mechanisms coordinating the transformation of molecularly heterogeneous progenitor populations into a functional beating structure have remained incompletely resolved. Recent whole-embryo single-cell spatial transcriptomic atlases have begun to resolve the broader organizational logic of early mouse organogenesis^23,67–69^; however, cardiac progenitor populations, heart field boundaries, and the morphogenetic dynamics driving heart tube formation remain incompletely captured in these whole-embryo studies. Here, we present a comprehensive 4D single-cell spatial atlas of mouse cardiogenesis spanning E6.75 to E12.5, generated by integrating MERFISH with three-dimensional tissue reconstruction across 11 developmental time points. By capturing approximately 1 million cells across 25 volumetric reconstructions, including both wild-type and gene knockout heart samples, this resource resolves 84 distinct cell populations at single-cell resolution within intact tissue architecture, enabling a systematic investigation of how spatial organization, lineage identity, and local signaling environments are coordinated during heart tube morphogenesis.

A central finding of this work is that heart field progenitor populations at the cardiac crescent stage occupy spatially segregated domains arranged around a cavity within a three-dimensional arch-like structure, with each population exhibiting distinct morphogenetic behaviors. FHF/JCF progenitors are located in dorsolateral regions; SHF populations localize medially; and CC-CM cells are interposed between these domains, forming the central myocardial core. Within this arch-like architecture, these three heart fields exhibit interconnected spatial relationships that create a cavity-like structure, initiating the earliest events of heart tube formation. This spatial partitioning is established prior to overt morphogenesis and is maintained as the cardiogenic mesoderm folds to form the primitive heart tube. These observations are consistent with, and mechanistically extend, recent single-cell transcriptomic studies that mapped FHF/JCF progenitors to the lateral side of the cardiogenic mesoderm and SHF cells to medial domains, and which identified the FHF/JCF as a key source of FHF progenitors expressing *Hand1* and *Mab21l2* that contribute progressively to the ventral venous pole of the early heart tube^6,8^. Our data provide a higher resolution volumetric spatial framework for these populations, directly visualizing the three-dimensional architecture from which their morphogenetic behaviors emerge.

The spatial interposition of CC-CM cells between FHF/JCF and SHF domains, and their restriction to the central region of the cardiogenic mesoderm after E7.5, raises important questions about the lineage origins of early differentiating cardiomyocytes. The positioning of CC-CM between FHF/JCF and SHF territories, rather than exclusively within the FHF domain, suggests that the earliest differentiating cardiomyocytes may receive contributions from both heart fields at the cardiac crescent stage, consistent with the recent scRNA-seq studies showing that two developmental trajectories contribute to the early differentiated CMs^8,34^. This is also in line with prior lineage-tracing studies using the *Mef2c-AHF-Cre* mouse, which labels not only outflow tract and right ventricular cardiomyocytes but also left ventricular cardiomyocytes in the interventricular septum regions^70^.

Importantly, our integrative morphometric vector field analyses reveal a spatial gradient of predicted morphogenetic behaviors across the cardiogenic mesoderm that corresponds to the organization of distinct heart field progenitors. During the transition from the arch-like cardiogenic mesoderm to the hemi-tubular heart structure, FHF/JCF progenitors occupying the outer lateral regions exhibit pronounced ventromedial displacement and higher inferred velocity, acceleration, and divergence than SHF progenitors residing in the inner medial regions. Elevated curl within the anterior cardiogenic mesoderm, where CC-CM cells are enriched, further delineates the interface between regions exhibiting distinct movement dynamics. These findings suggest that cardiogenic mesoderm folding involves coordinated regional differences in cellular movement and tissue deformation. Thus, the spatial organization of heart field progenitors may not only determine their contributions to distinct cardiac structures but also establish the morphogenetic heterogeneity underlying early heart tube formation. The integration of these predicted morphogenetic behaviors with spatially resolved molecular profiles provides an opportunity to identify candidate regulatory genes and signaling pathways underlying regional differences in cellular movement. Future targeted genetic perturbation studies will be necessary to determine the functional roles of these candidate regulators in cardiogenic mesoderm folding and heart tube formation.

Together, the 4D spatial atlas, morphogenetic insights, and conceptual frameworks presented here establish a new foundation for understanding the cellular and molecular logic of cardiac morphogenesis. This multi-modal resource, which spans from gastrulation to four-chamber morphogenesis with a total of 11 time points and mutant phenotypes at single-cell spatial resolution and whole 3D embryo and heart scale, should serve as a reference for future studies of heart development, congenital heart disease mechanisms, and the optimization of directed differentiation protocols toward regionally defined cardiac progenitor and cardiomyocyte fates. Beyond its applications in developmental biology, this dataset has already been used in the Virtual Embryo Challenge (https://virtualembryo.ai/challenge), providing a resource for developing and benchmarking computational approaches to modeling embryonic development. More broadly, this resource provides a foundation for developing artificial intelligence-based virtual embryo models^71,72^ that move beyond individual virtual cells to capture the integrated, multiscale, and spatiotemporal dynamics of developing organs and embryos, ultimately enabling predictive modeling of organogenesis in both normal and perturbed developmental contexts.

## Supplementary Figures

**Figure S1.**
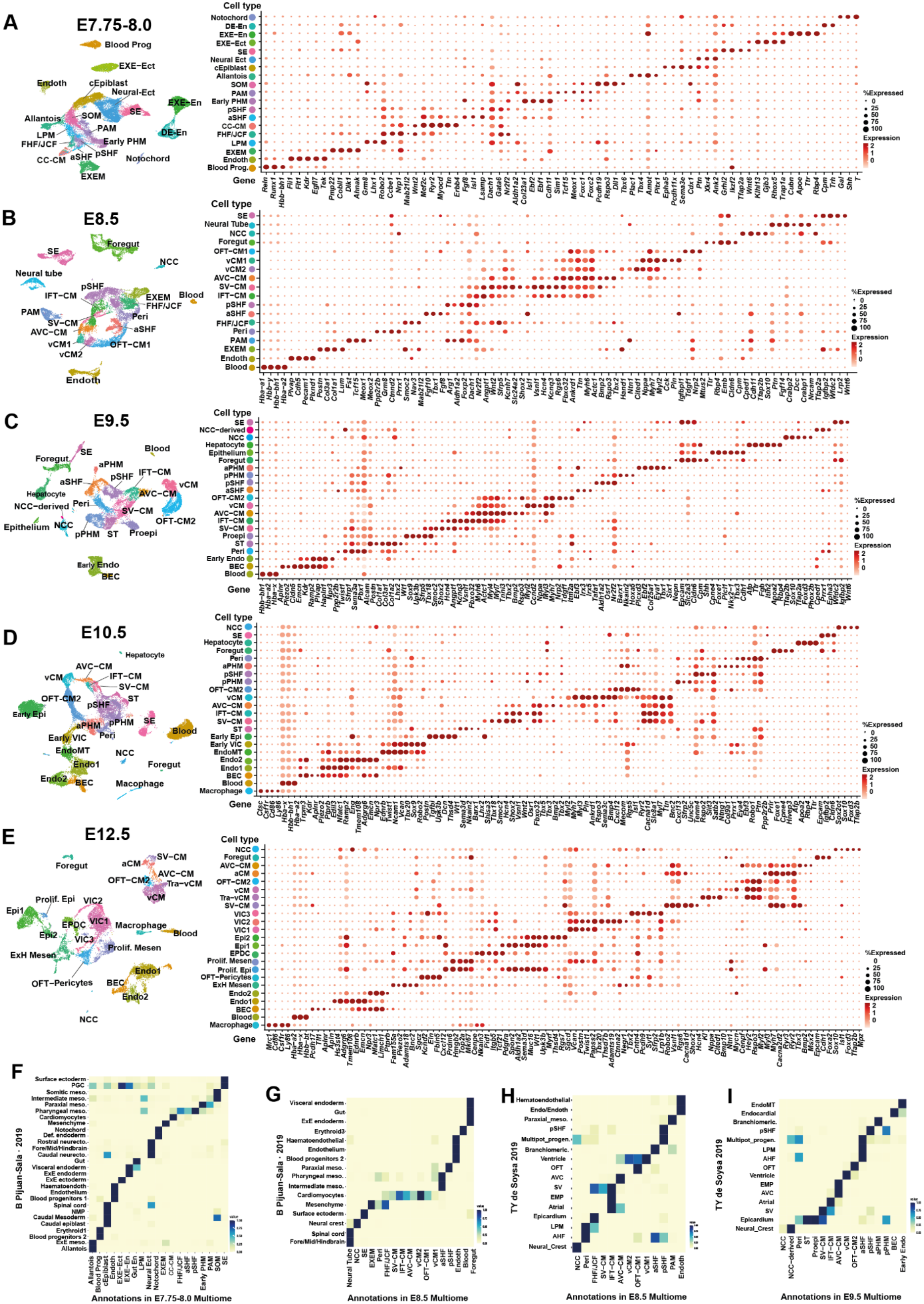
Developmental cell population annotation of single-cell multiome clusters across mouse embryonic developmental stages. (A-E) UMAP embeddings (left) display cluster annotations for each developmental stage, with cells colored by assigned cell population as determined by expression of canonical marker genes. Corresponding bubble plots (right) show the normalized expression level (bubble color) and percentage of expressing cells (bubble size) for select marker genes across annotated clusters. Data are shown for five embryonic timepoints: E7.75-8.0, E8.5, E9.5, E10.5, and E12.5. (F-I) Label transfer analysis shows cell population correspondence between the multiome dataset in this study and previously published datasets. Cell population annotation abbreviations can be found in Table S2.

**Figure S2.**
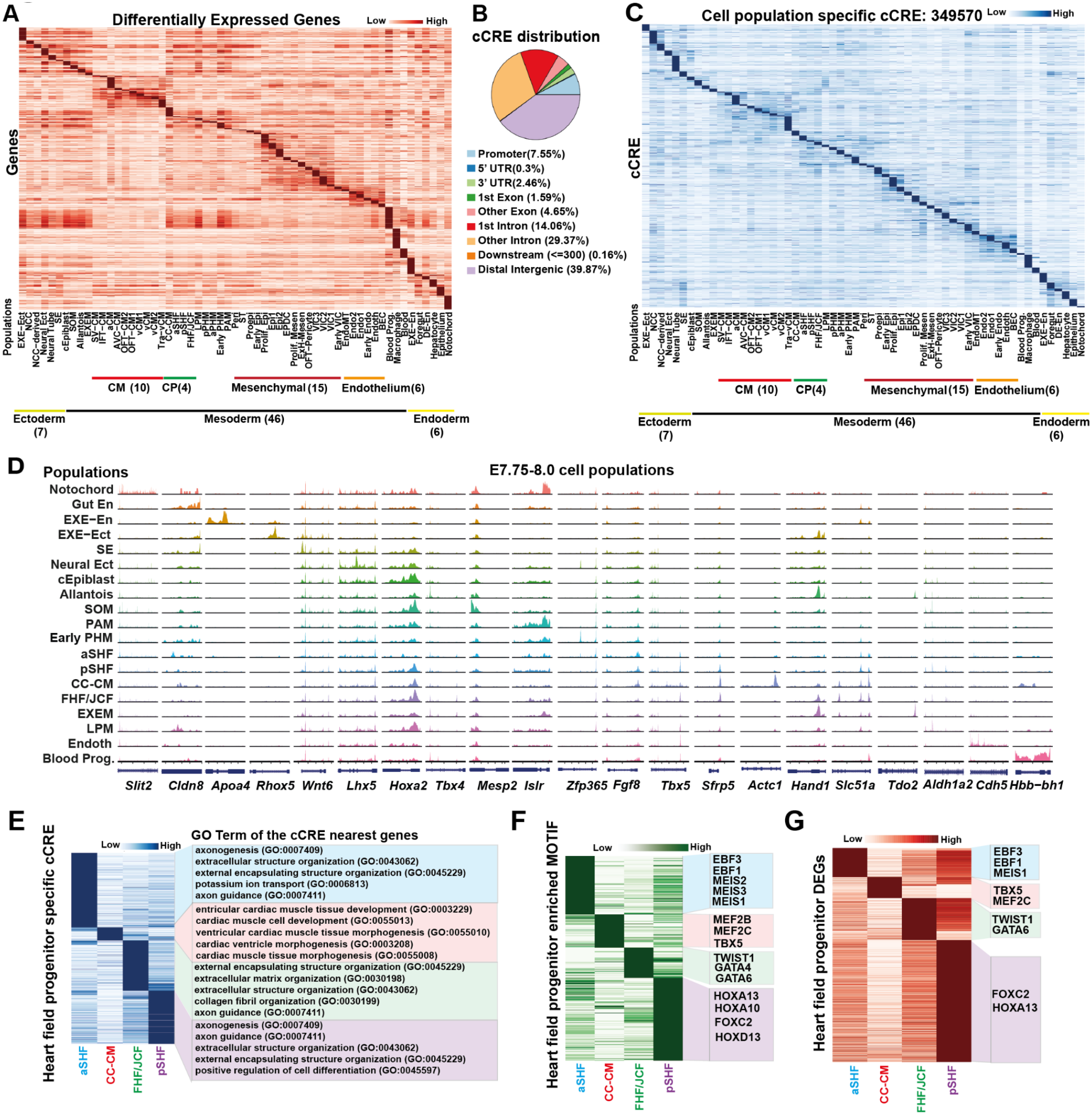
Differentially expressed genes and chromatin accessibility landscape in early developmental cardiac-related cell populations. (A) Heatmap shows cell population-specific marker genes across 59 cell populations from E7.75-12.5 multiome data. log₂FC ≥ 1; adjusted *p* < 0.05. (B) Pie chart shows the genome-wide distribution of chromatin accessibility peaks across the entire dataset from E7.75-12.5. (C) Heatmap shows row-normalized chromatin accessibility of 349,570 cell population–specific cCREs across the entire dataset from E7.75-12.5, log₂FC ≥ 1; adjusted *p < 0.05*. (D) Representative gene body tracks illustrate chromatin accessibility peaks at marker gene loci specific to individual cell populations at E7.75-8.0. (E) Heatmap shows heart field progenitor-specific chromatin accessibility peaks (cCREs, log₂FC ≥ 0.5; adjusted *p* < 0.05) and Gene Ontology (GO) terms of genes nearest to these cCREs. (F) Heatmap shows transcription factor motif enrichment across different heart field progenitors. log₂FC > 0; adjusted *p* < 0.05. (G) Heatmap shows the expression of differentially expressed genes (DEGs) (log₂FC ≥ 0.5; adjusted *p* < 0.05) across different heart field progenitors. Cell population annotation abbreviations can be found in Table S2.

**Figure S3.**
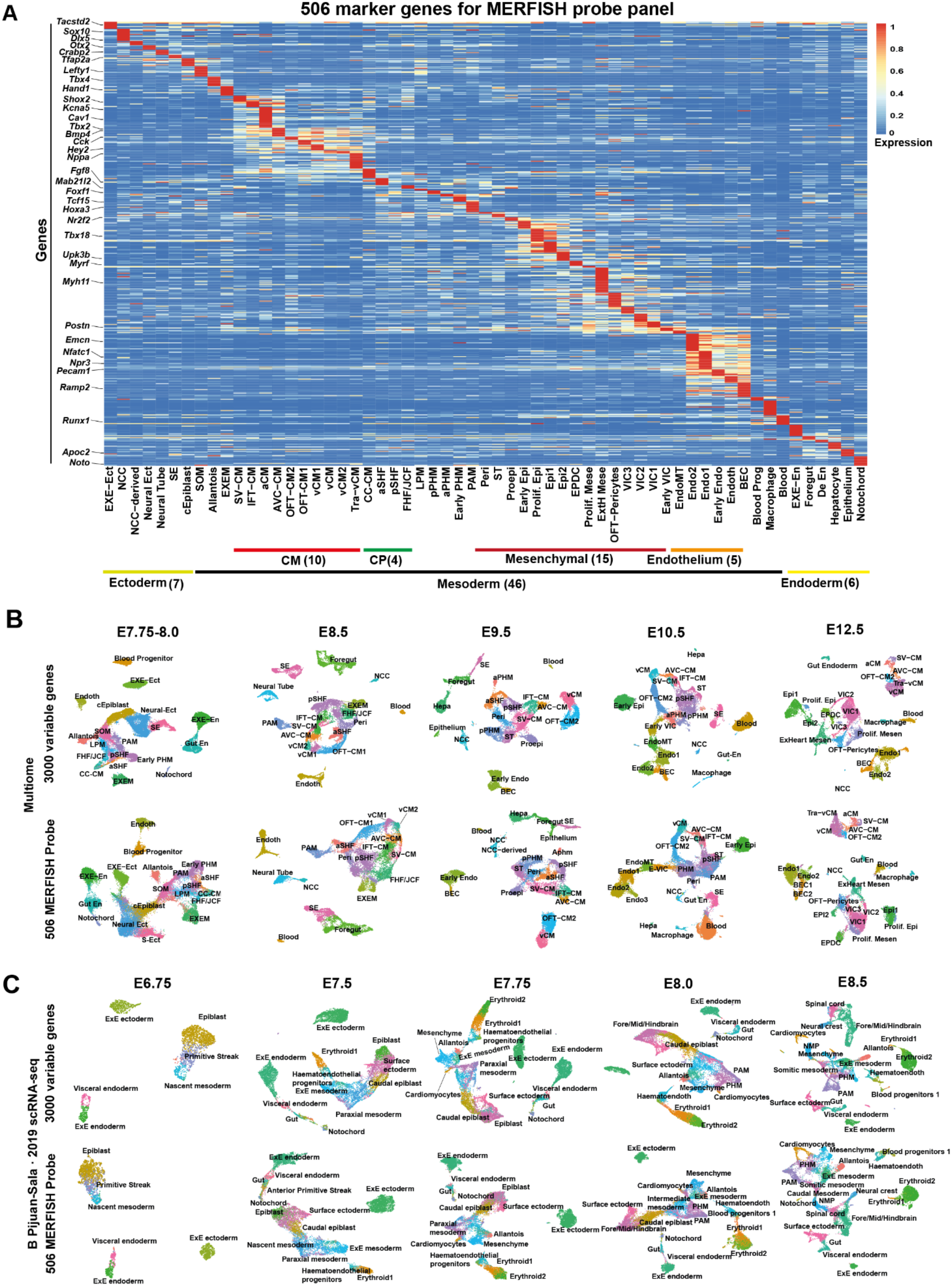
Molecular definition and gene panel validation of cardiac cell population identity across single-cell datasets. (A) Heatmap shows cell population-specific marker genes, as identified by NS-Forest2 classifier, for the 59 distinct cell populations across the developing heart from E7.75-12.5. (B-C) UMAPs show cardiac cell populations identified at each developmental stage using either the top 3,000 variable genes (top) or the 506 MERFISH genes (bottom). The transcriptional differences between clusters are preserved with this limited set of genes in both our multiome dataset (B) and the published dataset (C). Colors represent the cluster annotations. Cell population annotation abbreviations can be found in Table S2.

**Figure S4.**
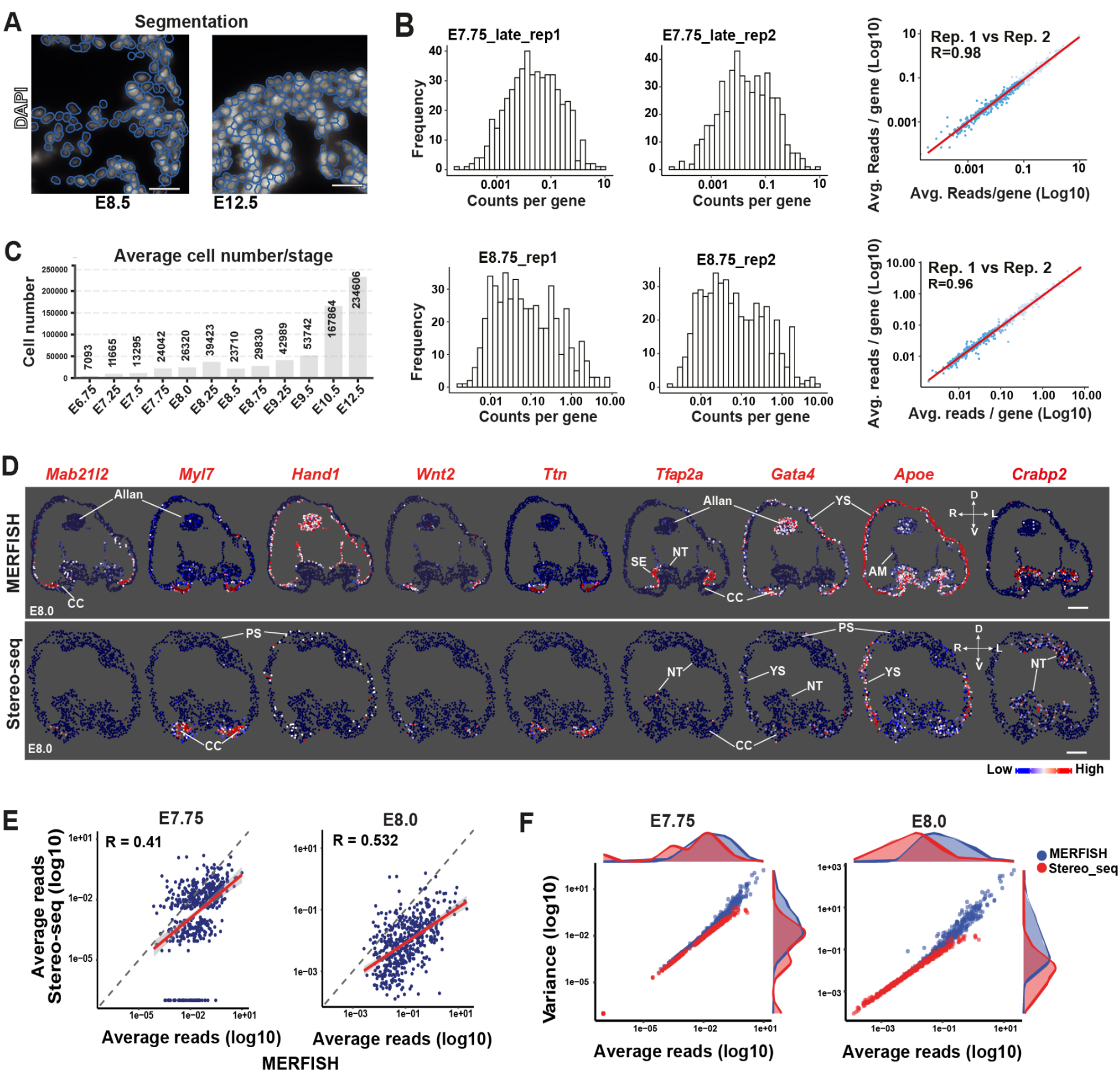
Quality control analysis of MERFISH data. (A) Cell boundaries in MERFISH datasets were segmented using CellPose 2, with DAPI staining image serving as the input for cell segmentation. Scale bar, 25 µm. (B) Pearson correlation analysis of gene counts across the 506 MERFISH-targeted genes demonstrates high reproducibility among the biological replicates, with correlation coefficients (r) exceeding 0.9. (C) Bar chart shows number of cells captured at each developmental stage in the MERFISH dataset. (D) Spatial gene expression comparison between MERFISH and Stereo-seq on similar E8.0 embryo sections. The upper panel shows MERFISH, and the lower panel shows Stereo-seq. Consistent gene expression patterns are observed across both platforms. The MERFISH section contains the allantois, whereas the Stereo-seq section lacks the allantois in the dorsal region. Scale bar, 100 µm. (E) Scatter plots show the log-transformed average read counts for MERFISH versus Stereo-seq at E7.75 and E8.0. The platforms demonstrated Pearson correlations of R = 0.41 and R = 0.532, respectively, indicating cross-platform consistency in gene detection. The majority of genes fall below the diagonal identity line, and the regression line (red) is skewed toward the x-axis, demonstrating the higher sensitivity and read capture efficiency of MERFISH compared to Stereo-seq. (F) Scatter plots display the average read counts versus variance on a log10 scale. MERFISH demonstrates higher overall sensitivity compared to Stereo-seq. For genes with equivalent average read counts, MERFISH exhibits consistently higher variance, indicating a superior dynamic range. Marginal density plots illustrate the global distributions for each metric. Orientation: D (dorsal), V (ventral), L (left), R (right). Allan, allantois; CC, cardiac crescent; PS, primitive streak; SE, surface ectoderm; NT, neural tube; AM, amnion; YS, yolk sac.

**Figure S5.**
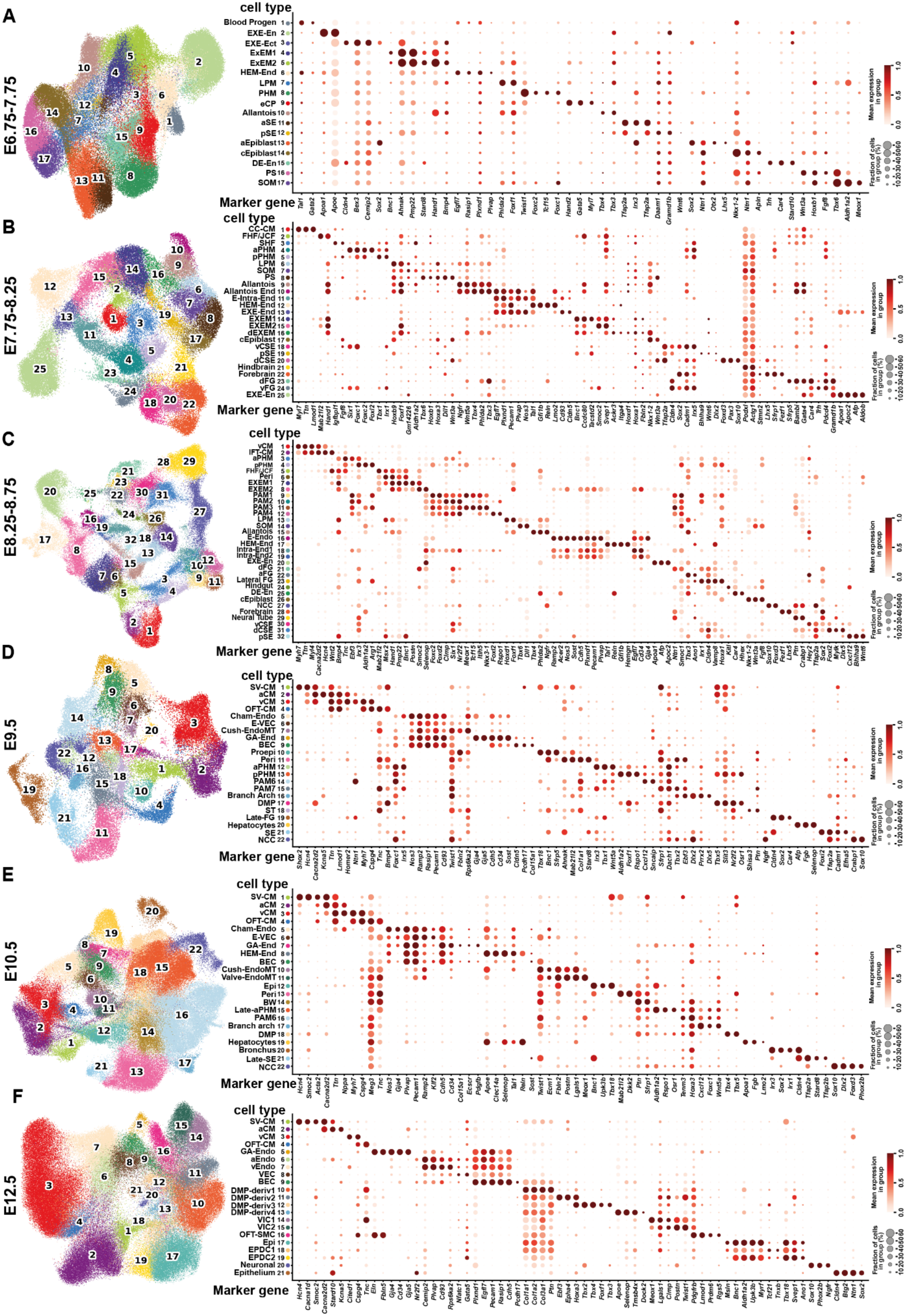
MERFISH analysis reveals dynamic cell populations in the developing mouse embryo and heart. (A-F) UMAP embeddings displaying transcriptionally distinct cell clusters, annotated by cell population based on canonical marker gene expression and colored accordingly (left panels). Corresponding bubble plots illustrate the expression levels and detection frequency of defining marker genes across all identified clusters at each developmental stage (right panels). Cell population annotation abbreviations can be found in Table S6.

**Figure S6.**
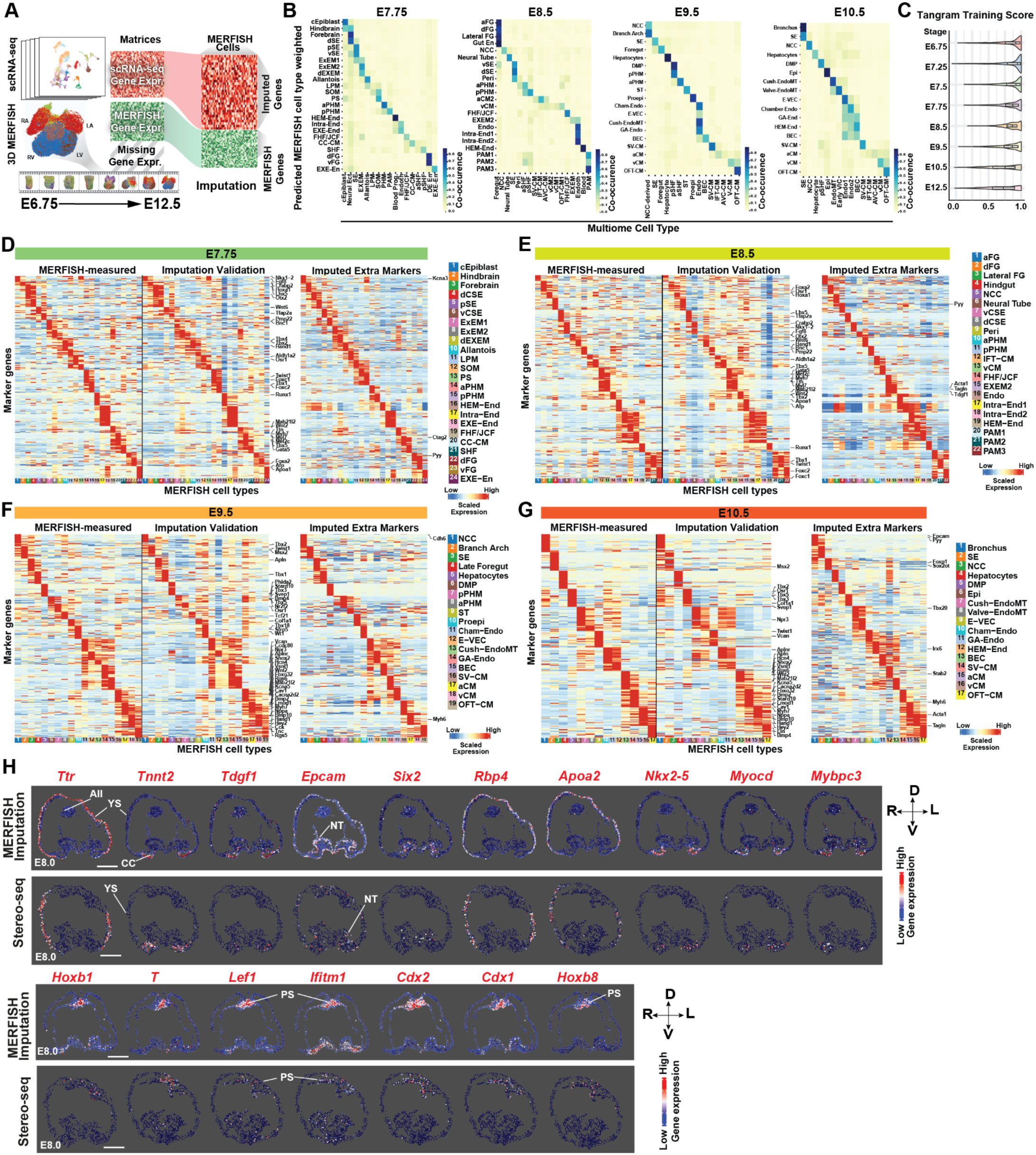
Integration of MERFISH and scRNA-seq reconstructs the spatiotemporal transcriptional landscape of the developing embryos or hearts. (A) Schematic shows the computational workflow (Tangram^39^) used to map reference single-cell RNA-seq datasets onto the 3D spatial coordinates of MERFISH measurements and create spatially resolved maps of imputed gene expression. (B) Heatmap shows concordance of cell population assignments between Tangram-mapped scRNA-seq and the MERFISH cell type annotation. (C) Violin plots show the similarity score between imputed and MERFISH detected 506 genes, stratified by stage. (D-G) Heatmaps comparing the expression of established cell population marker genes across three conditions: MERFISH-measured expression (left), Tangram-imputed expression for the same marker genes (middle), and Tangram-imputed expression for additional marker genes not directly measured by MERFISH (right). Columns represent individual cells grouped by annotated cell population, demonstrating the ability of Tangram imputation to recover biologically meaningful expression patterns beyond the MERFISH gene panel. (H) Comparison of Tangram-imputed expression (upper panel) and Stereo-seq expression (lower panel) in similar sections of the E8.0 embryo. Consistent gene expression patterns are observed across the two platforms. Scale bar, 100 µm. Scale bar, 200 µm. Orientation: A (anterior), P (posterior), D (dorsal), V (ventral), L (left), R (right). Allan, Allantois; YS, Yolk sac; CC, Cardiac crescent; Neural Ect, Neural ectoderm; PS, Primitive streak. Cell population annotation abbreviations can be found in Table S2 and S6.

**Figure S7.**
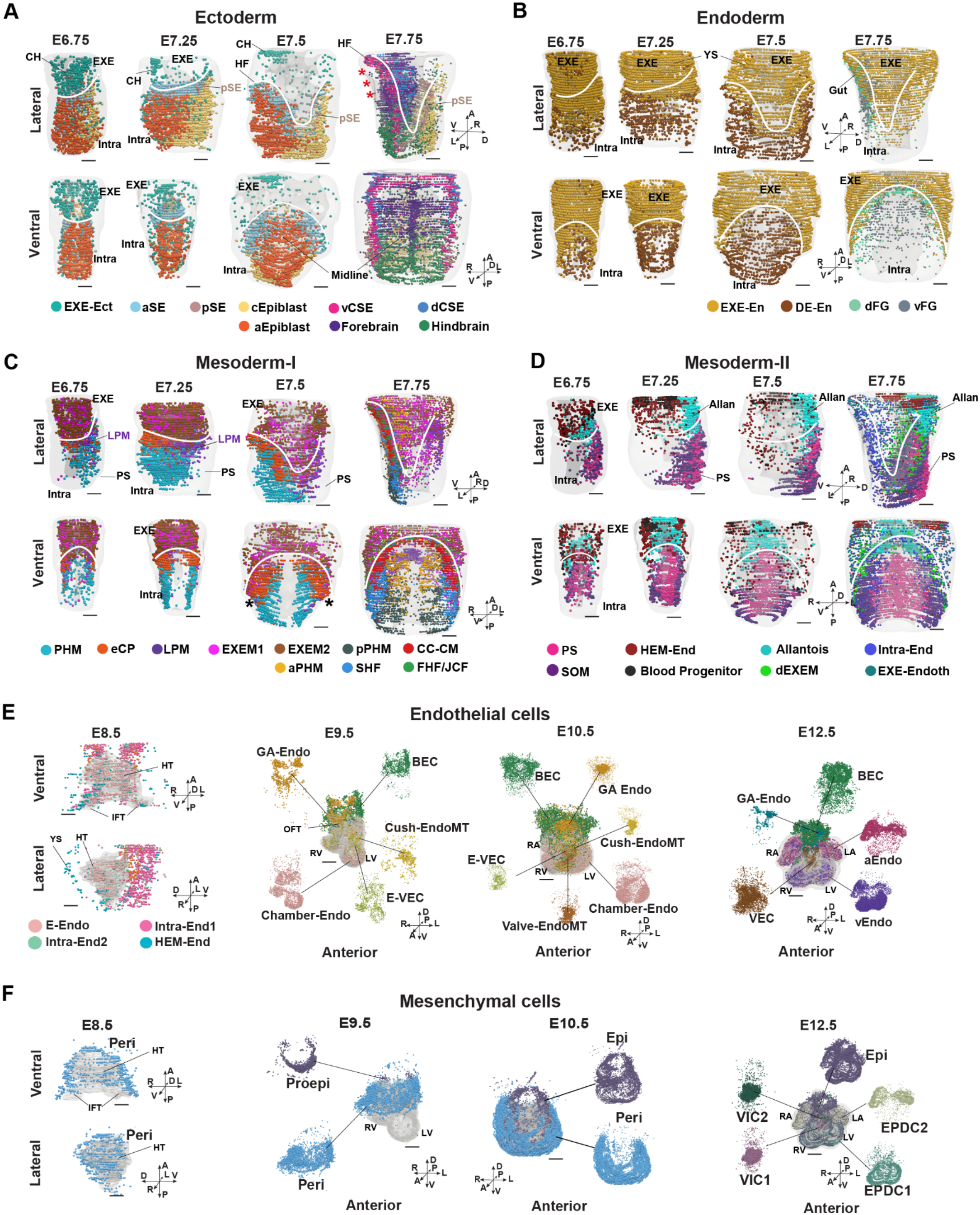
**3D visualization of specific cell populations in embryos and developing hearts.**(A-D) Ectoderm (A), Endoderm (B) and mesoderm (C, D) cell populations were spatially mapped in the 3D embryos at E6.75-7.75. Both lateral (up panel) and ventral (bottom panel) views are shown. White curved line indicates the boundary between the extra-embryonic and intraembryonic tissue. Red asterisks indicate ventral tissue invagination. Scale bar, 100 µm. (E, F) Endothelial (E) and mesenchymal (F) cell populations were spatially mapped in the 3D heart from E8.5 to E12.5. Both lateral and ventral views for E8.5, and anterior views for E9.5-12.5, were shown. Scale bar, 200 µm. Orientation: A (anterior), P (posterior), D (dorsal), V (ventral), L (left), R (right). aPHM, anterior pharyngeal mesoderm; aSE, anterior surface ectoderm; aEpiblast, anterior epiblast; AM, amnion; BEC, blood vessel endothelial cells; cEpiblast, caudal epiblast; CH, chorion; cush-EndoMT, cushion endothelial-to-mesenchymal transition; DE-En, definitive endoderm; dCSE, dorsal cranial surface ectoderm; dFG, dorsal foregut; E-Endoth, early endocardium; End, endothelium; Epi, epicardium; EPDC, epicardium-derived cells; EXE, extra-embryonic; E-VEC, Early valve/cushion endothelial cells; EXE-Ect, extraembryonic ectoderm; EXE-En, extraembryonic endoderm; EXEM, extraembryonic mesoderm; GA-Endo, great artery endothelial cells; HEM-End, hemogenic endothelium; HF, head fold; HT, heart tube; Intra, intra-embryonic; Intra-end, intra-embryonic endothelium; IFT, inflow tract; LA, left atrium; LV, left ventricle; LPM, lateral plate mesoderm; NCC, neural crest cells; OFT, outflow tract; eCP, early cardiac progenitors; Peri, pericardium; PHM, pharyngeal mesoderm; Proepi, proepicardium; PS, primitive streak; pEXEM, posterior extraembryonic mesoderm; pPHM, posterior pharyngeal mesoderm; RA, right atrium; RV, right ventricle; SOM, somitic mesoderm; VEC, valve endothelial cells; VIC, valve interstitial cells; vCSE, ventral cranial surface ectoderm; vFG, ventral foregut; vEndo, ventricular endocardium; YS, yolk sac.

**Figure S8.**
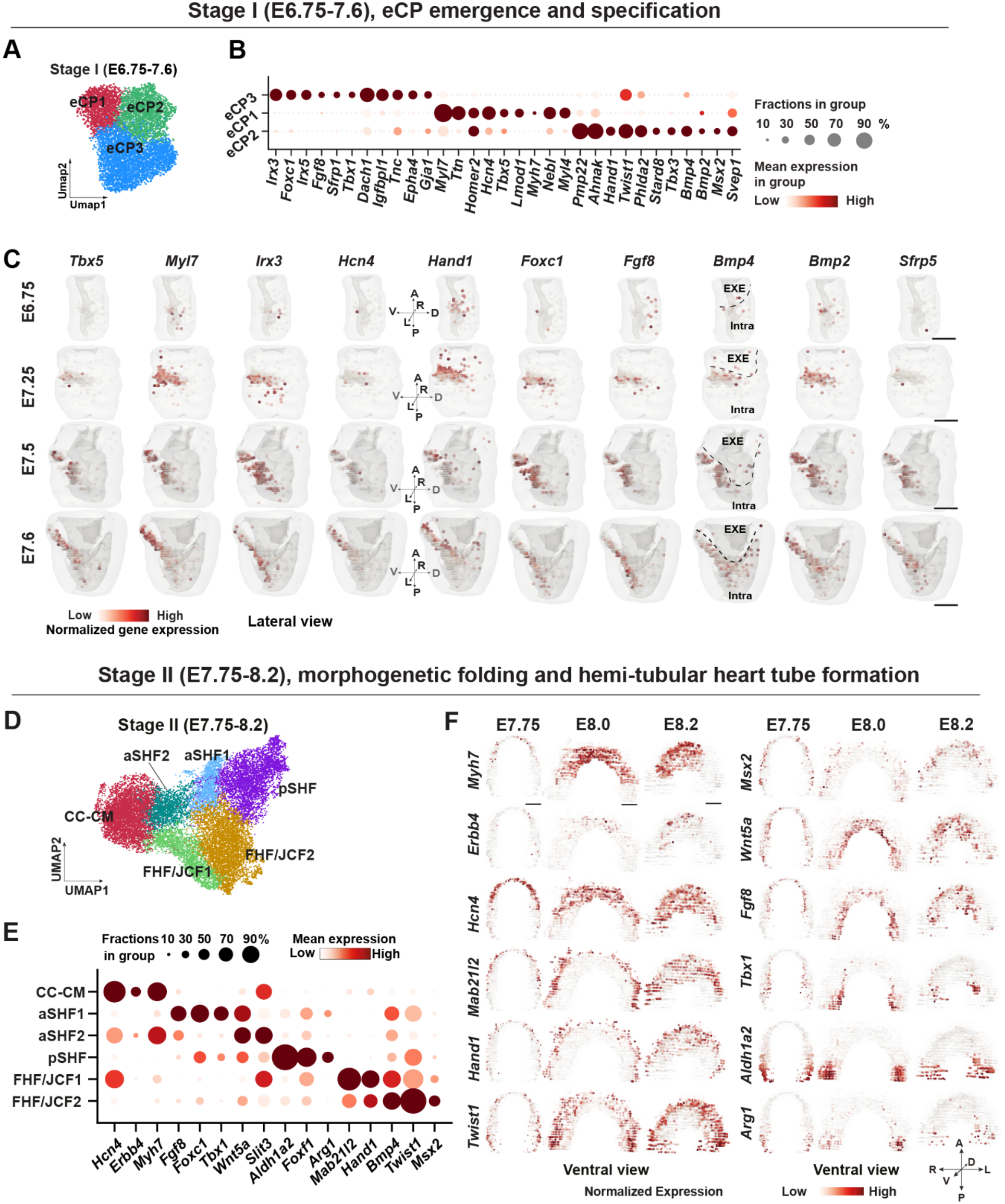
Heart field progenitors emerge from the mesoderm and exhibit distinct spatial patterning during early gastrulation. (A) UMAP visualization of eCP1, eCP2, and eCP3 early cardiac progenitor subpopulations from E6.75-7.6 MERFISH (Stage I, eCP emergence and specification). (B) Bubble plot shows the expression of marker genes for eCP1, eCP2, and eCP3 early cardiac progenitor subpopulations in stage I. (C) MERFISH-detected marker gene expression on 3D reconstructions of early cardiac progenitors at E6.75, E7.25, E7.5, and E7.6. Only early cardiac progenitors were included in the gene expression analysis. Black dashed lines indicate the boundary between extra-embryonic and intra-embryonic tissues; Scale bar, 200 µm. (D) UMAP visualization of each heart field progenitor subpopulation from E7.75-8.2 MERFISH (Stage II, morphogenetic folding of arch-like cardiogenic mesoderm and hemi-tubular heart tube formation). (E) Bubble dot plot shows the expression of marker genes for heart field progenitor subpopulations in Stage II. (F) Spatial expression plots of MERFISH-detected marker genes mapped onto the ventral view of 3D MERFISH cardiogenic mesoderm at E7.75, E8.0, and E8.2. Scale bar, 100 μm. Orientation: A (anterior), P (posterior), D (dorsal), V (ventral), L (left), R (right). aSHF, anterior second heart field; CC-CM, cardiac crescent cardiomyocytes; EXE, extra-embryonic; eCP, early cardiac progenitors; FHF/JCF, first heart field/juxta-cardiac field; Intra, intra-embryonic; pSHF, posterior second heart field.

**Figure S9.**
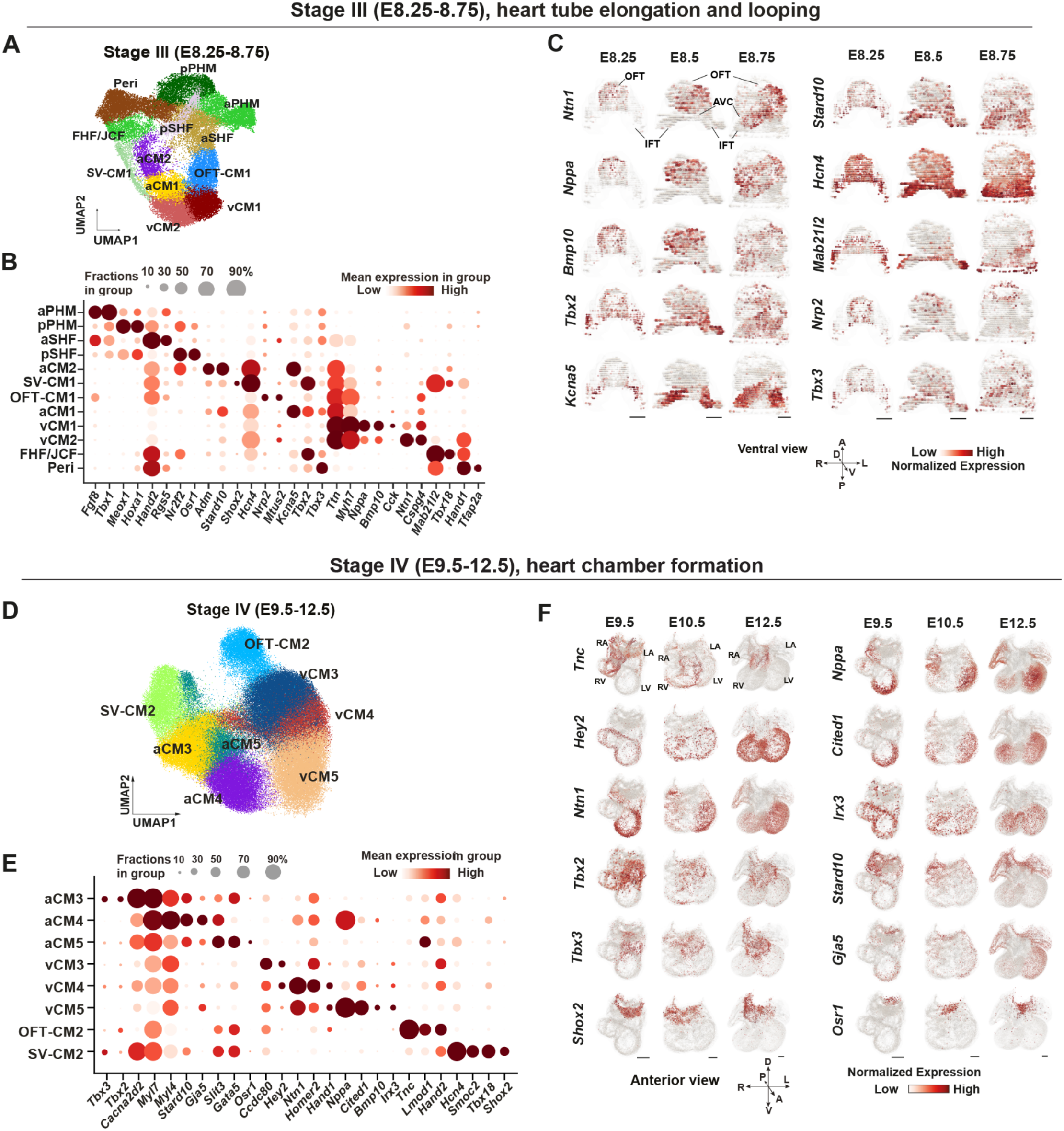
Molecular and spatial analyses reveal cardiac development across stage III-IV. (A) UMAP shows cardiac subpopulations from E8.25-8.75 MERFISH (Stage III, heart tube elongation and looping). (B) Bubble plot shows the expression of MERFISH-detected marker genes for cardiac subpopulations in Stage III. (C) Spatial mapping of MERFISH-detected marker gene expression onto cardiomyocytes in the 3D heart during Stage III. Scale bar, 100 µm. (D) UMAP shows cardiac subpopulations from E9.5-12.5 MERFISH (Stage IV, heart chamber formation). (E) Bubble plot shows MERFISH-detected marker gene expression of each cardiac subpopulation in Stage IV. (F) Spatial mapping of MERFISH-detected marker gene expression onto cardiomyocytes in the 3D heart during Stage IV. Scale bar, 200 µm. Orientation: A (anterior), P (posterior), D (dorsal), V (ventral), L (left), R (right). aCM, atrial cardiomyocytes; aSHF, anterior second heart field; AVC, atrioventricular canal; CC-CM, cardiac crescent cardiomyocytes; FHF/JCF, first heart field/juxta-cardiac field; IFT, inflow tract; LA, left atrium; LV, left ventricle; OFT, outflow tract; OFT-CM, outflow tract cardiomyocytes; pSHF, posterior second heart field; Peri, pericardium; PHM, pharyngeal mesoderm; RA, right atrium; RV, right ventricle; SV, sinus venosus; SV-CM, sinus venosus cardiomyocytes; vCM, ventricular cardiomyocytes.

**Figure S10.**
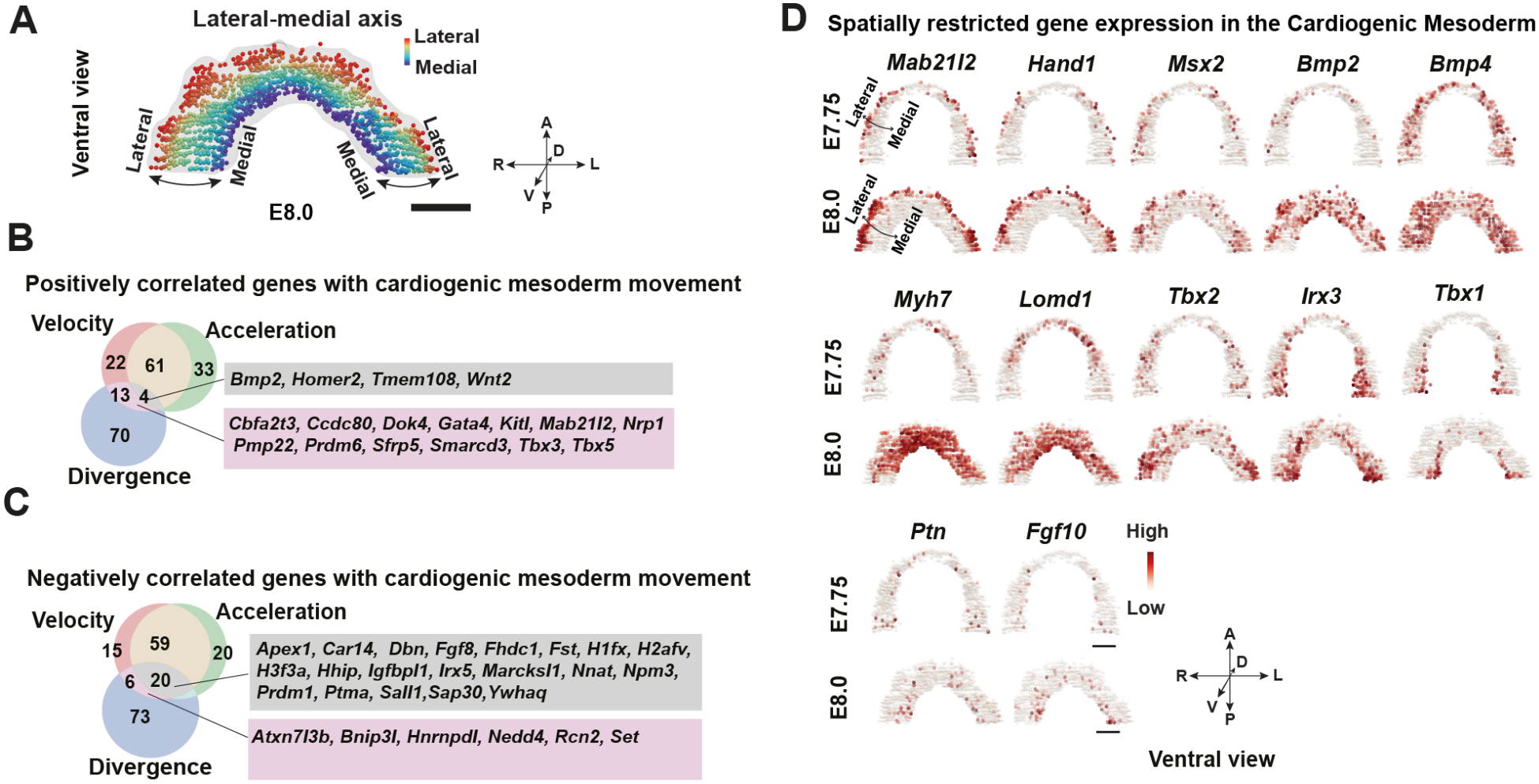
Morphogenic vector analysis reveals the molecular mechanisms underlying arch-like cardiogenic mesoderm folding. (A) Spatial gradient map of the lateral-medial axis in the 3D cardiogenic mesoderm at E8.0. Colors indicate relative positional identity along the lateral-medial axis, with blue representing medial regions and red representing lateral regions. Scale bar: 100 μm. (B) Venn diagram shows the genes positively correlated with velocity, divergence, and acceleration. (C) Venn diagram shows the genes negatively correlated with velocity, divergence, and acceleration. (D) Spatial mapping of key gene expression patterns in the 3D cardiogenic mesoderm at E7.75 and E8.0. Scale bar, 100 µm. Orientation: A (anterior), P (posterior), D (dorsal), V (ventral), L (left), R (right).

**Figure S11.**
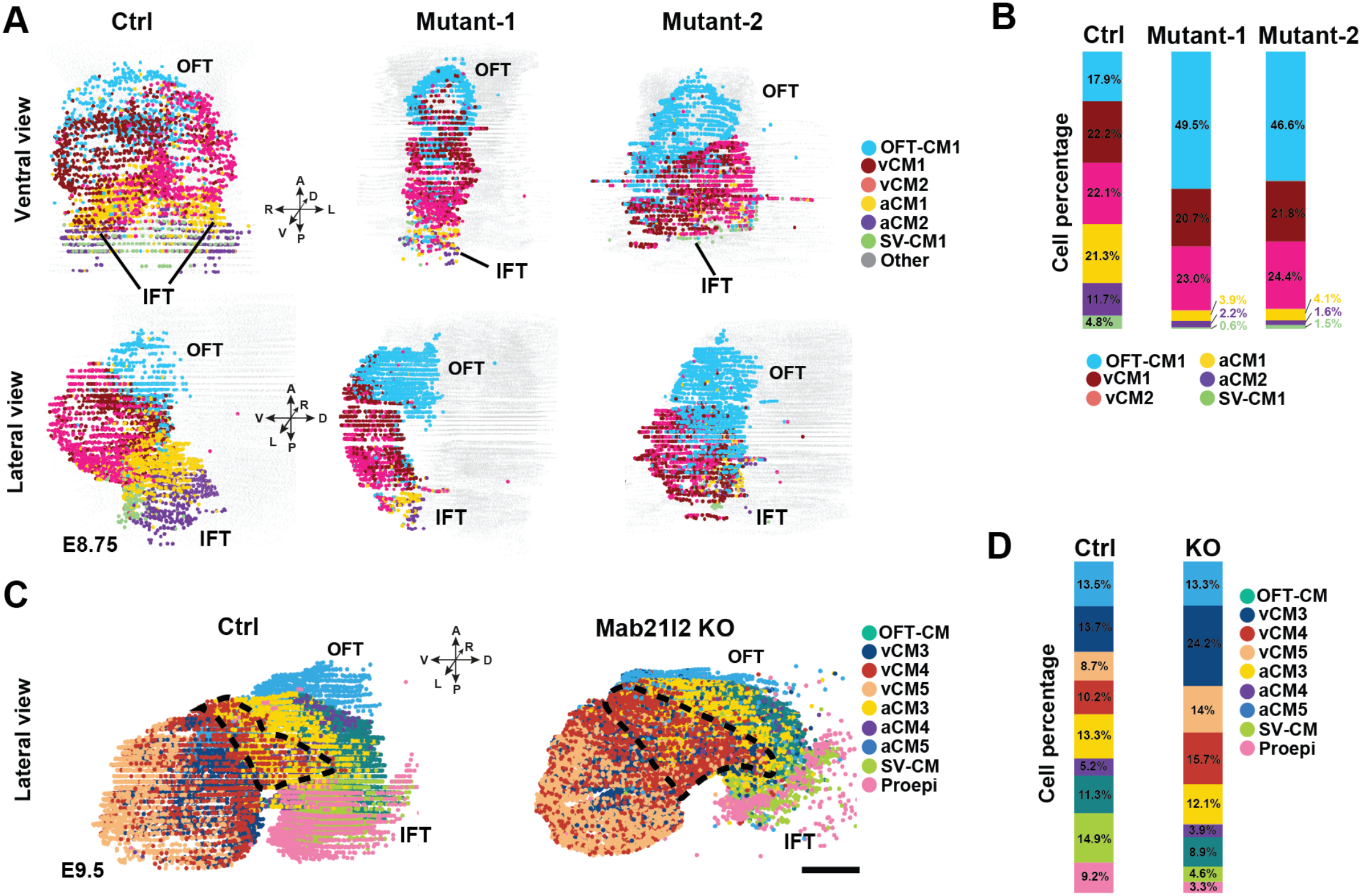
3D Reconstruction of the *Gata4/6* compound CKO and *Mab21l2* KO embryo heart. (A) 3D MERFISH spatial reconstructions reveal altered spatial distribution and cell organization of cardiac subpopulations in *Gata4/6* compound CKO (*Mesp1-Cre;Gata4 f/f;Gata6 f/+*) embryos. Lateral and ventral views were shown. Scale bar, 100 µm. (B) Bar plot showing changes in cell number percentages across cardiac subpopulations between control and *Gata4/6* compound CKO embryos in the MERFISH dataset. (C) 3D MERFISH spatial reconstructions reveal altered spatial distribution and cell organization of cardiac subpopulations in *Mab21l2* KO heart. Dashed outlines highlight vCM4 cells extending into the atrioventricular canal. Left views were shown. Scale bar, 200 µm. (D) Bar plot showing changes in cell number percentages across cardiac subpopulations between control and *Mab21l2* KO embryos in the MERFISH dataset. Orientation: A (anterior), P (posterior), D (dorsal), V (ventral), L (left), R (right). IFT, inflow tract;OFT, outflow tract.

## Methods

### Deposited data

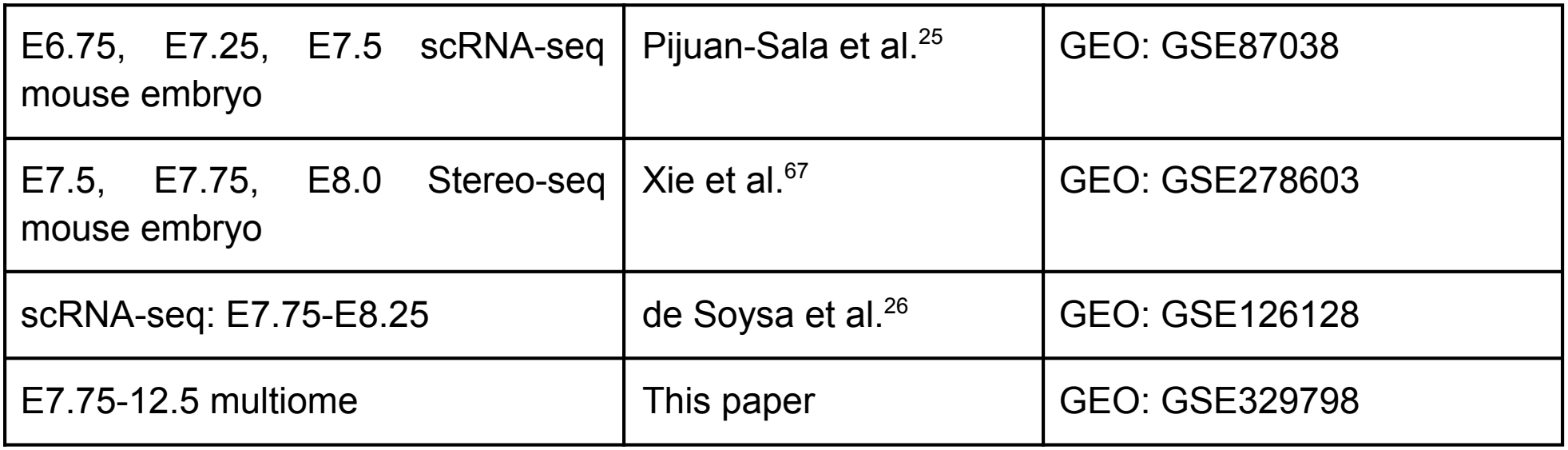

|  |  |  |
|---|---|---|
| E6.75, E7.25, E7.5 scRNA-seq mouse embryo | Pijuan-Sala et al.<sup>25</sup> | GEO: GSE87038 |
| E7.5, E7.75, E8.0 Stereo-seq mouse embryo | Xie et al.<sup>67</sup> | GEO: GSE278603 |
| scRNA-seq: E7.75-E8.25 | de Soysa et al.<sup>26</sup> | GEO: GSE126128 |
| E7.75-12.5 multiome | This paper | GEO: GSE329798 |

### Experimental models: organisms/strains

|  |  |
|---|---|
| *Gata4 f/f* | Watt AJ , et al.<sup>32</sup> |
| *Gata6 f/f* | Sodhi CP , et al.<sup>73</sup> |
| *β-Catenin f/f* | Brault V , et al.<sup>74</sup> |
| *Mesp1-Cre* | Saga et al.<sup>75</sup> |
| *Mab21l2 KO* | This paper |

### Software and algorithms

|  |  |  |
|---|---|---|
| R version 4.5.2 | R Core Team (2024)<sup>76</sup> | https://www.r-project.org/ |
| Spateo | Qiu et al.<sup>23</sup> | https://github.com/aristoteleo/spateo-release |
| Seurat (v4.3.0) | Hao, et al.<sup>77</sup> | https://satijalab.org/seurat |
| Tangram | Biancalani, et al.<sup>39</sup> | https://github.com/broadinstitute/Tangram |
| ggplot2 | Wickham, et al.<sup>78</sup> | https://ggplot2.tidyverse.org/ |
| ComplexHeatmap | Gu et al.<sup>78,79</sup> | https://github.com/jokergoo/ComplexHeatmap |
| Cellpose2 | Pachitariu and Stringer.<sup>83</sup> | https://github.com/MouseLand/cellpose |
| SCENIC+ | Bravo González -Blas et al.<sup>84</sup> | https://scenicplus.readthedocs.io/en/latest/ |
| Scanpy | Wolf et al.<sup>38</sup> | https://github.com/scverse/scanpy |
| Signac (v1.13.0) | Stuart et al.<sup>85</sup> | https://github.com/stuart-lab/signac/releases |
| SoupX | Young and Behjati.<sup>86</sup> | https://github.com/constantAmateur/SoupX |
| Scrublet | Wolock et al.<sup>87</sup> | https://github.com/swolock/scrublet |
| DESeq2 | Love et al.<sup>115</sup> | https://bioconductor.org/packages/DESeq2 |
| MERlin | Emanuel and Babcock.<sup>88,88</sup> | https://github.com/emanuega/MERlin |

### Experimental model and subject details

#### Animal subjects

Animal studies were conducted in strict compliance with protocols approved by the Institutional Animal Care and Use Committee of the University of California, San Diego (UCSD) (A3033-01) and the *Guide for the Care and Use of Laboratory Animals* published by the National Institutes of Health. Mice were kept in IVC disposable cages (Innovive), under a 12-hour light cycle and bred on the Black Swiss background (Charles River Labs). Timed mating was used to accurately stage embryos from E6.75 to E12.5 (**Table S1**). For each setup, one male mouse was housed with two female mice in the late afternoon. Females were checked for vaginal plugs between 8-10 am; the day of plug detection was defined as embryonic day (E) 0.5 at noon. Plugged females were separated from the male, while unplugged females were re-paired with the male again for subsequent mating attempts. Embryo dissections were performed at defined time windows, with dissections at 6-8 am corresponding to E (plug day + 0.25), 11 am-2 pm to E (plug day + 0.5), 6-9 pm to E (plug day + 0.75), and 9 am-12 pm to E (plug day + 1.0). For embryos older than E8.25, developmental staging was further refined by somite counting. For embryos younger than E8.25, staging was determined by comparing overall morphology and structural features with reference embryos from the EMAP database^89^. For embryos between E7.75 and E8.75, following RNAscope or MERFISH-based 3D reconstruction, heart developmental stage was further assessed by comparison with published benchmarks, including the following study by Esteban et al., 2022^90^.

### Embryo dissection for single-cell RNA-seq and 10x Multiome experiment library generation

To prepare single cells for 10x single-cell RNA sequencing (scRNA-seq) and multiome analysis, wild-type mouse embryos at stages E7.75, E8.5, E9.5, E10.5, and E12.5 were dissected in cold, sterile 1× PBS without Ca²⁺ and Mg²⁺ under a stereo microscope. Embryos were staged based on morphological criteria. For E7.75 embryos, 2-3 litters (approximately 15-25 embryos) were pooled. To enrich cardiac tissue, the posterior region, brain/neural folds, and distal extra-embryonic tissues were removed from approximately 75% of the embryos, while the remaining 25% were kept as whole embryos. For embryos older than E8.5, the brain, spinal cord, and posterior region were removed. In E9.5 embryos, additional dissection was performed to remove the distal yolk sac and amnion to further enrich cardiac cells. For β-catenin conditional knockout (CKO) embryos, samples were collected in cold, sterile 1× PBS. Either the tail or allantois was isolated for genotyping, and embryos were maintained in the medium containing 10% FBS during the genotyping process. Following genotype confirmation, embryos of the desired genotype were carefully dissected and pooled for downstream enzymatic digestion. The pooled embryos were placed into a 1.5 mL microfuge tube and incubated in 0.25% Trypsin-EDTA (Gibco, Catalog # 25200056) at 37°C with inversion every two minutes for 30 min until no visible tissue remained. The solution was pipetted once with a p1000 and neutralized by adding 0.75 ml DMEM containing 10% FBS (Gibco). Cells were then passed through a 100-μm cell strainer (BD Biosciences, Catalog # 352360) and single tdTomato+ cells were obtained by fluorescence-activated cell sorting (FACS) on a BD Influx Cell sorter (BD Biosciences). Living cells were gated on FSC, SSC, DAPI- for E7.75 embryos. After sorting, cells were centrifuged at 300g for 4 minutes and pooled or kept as individual embryos.

### Single-cell transcriptome library preparation and sequencing

Single-cell droplet libraries were prepared from cell suspensions sorted using the Sony SH800 according to the manufacturer’s instructions. Libraries were generated with the 10x Genomics Chromium Controller using the Chromium Next GEM Single Cell 3ʹ Reagent Kits v3.1 (PN-1000268) and Chromium i7 Multiplex Kit (PN-120262). Approximately 16,500 cells were loaded per reaction. Complementary DNA (cDNA) was amplified for 11 PCR cycles, and SPRISelect reagent (Beckman Coulter) was used for size selection and cleanup. Final library concentrations were measured using the Qubit dsDNA HS Assay Kit (Thermo Fisher Scientific), and fragment sizes were assessed with the Agilent TapeStation High Sensitivity D5000 system, confirming an average size of ∼500 bp. All libraries were sequenced twice on the HiSeq 4000 (Illumina) at the UCSD genomics core.

### Embryonic mouse heart nuclei isolation

For Single Cell Multiome analysis, single-nuclei suspensions were prepared using the 10x Chromium Nuclei Isolation Kit (10x Genomics, PN-1000494). Briefly, embryonic mouse hearts were transferred to a pre-chilled Sample Dissociation Tube, and 200 µL of lysis buffer was added. Tissue was dissociated using a pestle, followed by the addition of 300 µL lysis buffer and incubation on ice for 10 min. The dissociated material was applied to a Nuclei Isolation Column and centrifuged (16,000 × g, 20 s, 4°C). The flow-through was vortexed for 10 s to resuspend nuclei and centrifuged again (500 × g, 3 min, 4°C). The resulting pellet was resuspended in 500 µL Debris Removal Buffer and centrifuged (700 × g, 10 min, 4°C). The supernatant was discarded, and nuclei were washed twice in Wash and Resuspension Buffer (centrifugation at 500 × g, 5 min, 4°C each). Finally, nuclei were resuspended in 50-200 µL Resuspension Buffer, with the volume adjusted to achieve the desired concentration. Nuclei were vortexed briefly and counted using a hemocytometer. Samples were kept on ice and processed according to the 10x Genomics Single Cell Multiome ATAC + Gene Expression workflow.

### Single cell multiome ATAC + gene expression assay

Nuclei were isolated using the 10x Chromium Nuclei Isolation Kit (10x Genomics, PN-1000494) and resuspended in Resuspension Buffer to obtain a nuclei concentration of 3,230–5,000 nuclei/μL. A total of 15,400 nuclei were loaded onto the 10x Genomics Chromium Controller and processed according to the manufacturer’s recommendations. Single-cell Multiome ATAC + Gene Expression libraries were generated using the 10x Chromium Next GEM Single Cell Multiome ATAC + Gene Expression kit (10x Genomics, PN-1000283), following the manufacturer’s protocols. For ATAC library preparation, sample index PCR was amplified for 7 cycles. SPRISelect reagent (Beckman Coulter) was used for all size-selection and cleanup steps. ATAC fragment size distribution was assessed using the Agilent TapeStation High Sensitivity D5000 assay to determine the average library fragment size. For RNA library preparation, complementary DNA was amplified for 6 PCR cycles. SPRISelect reagent (Beckman Coulter) was again used for size selection and cleanup. Final RNA library concentrations were quantified using the Qubit dsDNA High Sensitivity Assay Kit (Thermo Fisher Scientific), and fragment size distribution was evaluated using the Agilent TapeStation High Sensitivity D5000 assay to confirm a normal distribution centered around ∼500 bp. Completed ATAC-seq and RNA-seq libraries were sequenced at the Institute for Genomic Medicine at UC San Diego on an Illumina NovaSeq X Plus instrument. 30K reads per cell for scRNA-seq and 30K reads per cell for ATAC-seq.

### 10X multiome data processing and clustering

Fastq files from 10X Single-cell Multiome (scRNA + scATAC) were aligned with the Cell Ranger ARC (v2.0.2) pipeline to create a count matrix for each modality using the mouse mm10 reference genome assembly. For each sample, cell count matrices generated by Cell Ranger were processed using Signac (v1.13.0) and Seurat (v4.3.0)^77,85^. Each sample was filtered for doublets, processed, and peakcalled using MACS2 separately. Scrublet^87^ and AMULET^87,91^ were used for doublet removal. SoupX was used for ambient contamination removal^86^. Quality control filtering was based on features, counts, mitochondrial percentage, TSS enrichment, and fragments. Following rigorous filtering and quality control, 31555 E7.75, 16787 E8.5, 17057 E9.5, 24979 E10.5, 12769 E12.5 cells were retained and used in downstream processing. Samples were combined, and a consensus peak set was generated from all samples. Peaks longer than 10 kb or shorter than 20 bp were removed from the consensus peak set. Gene expression assay was processed using the standard Seurat pipeline. Chromatin accessibility assay was processed using the standard Signac pipeline. The RNA assay was used for clustering, visualization, and identification of cell populations. Differential marker genes were identified for each cluster using FindAllMarkers. Differential cCREs were identified using DESeq2 pipeline^92^. Cell population annotations for each cluster were determined by reference prior literature.

### MERFISH probe design

The 506-gene MERFISH panel was curated in two steps. We began by identifying binary markers of each cell subpopulation of our 10X-multiome dataset using NS-Forest^36^. Afterwards, we incorporated additional genes that are well established markers of cell populations in mouse embryo development. We finally evaluated our gene panel using Spapros^37^ to show we could recapitulate all observed cell subpopulations using the selected 506 genes. The proposed gene panel was uploaded to Vizgen Gene Panel Design Portal and genes deemed unsuitable for MERFISH probes were replaced by a highly correlated gene.

### MERFISH sample preparation

Mouse embryos and hearts were dissected in RNase-free 1X PBS. For embryos younger than E8.5, the yolk sac was preserved. For embryos older than E10.5, hearts were carefully dissected in RNase-free 1X PBS. Samples were fixed in RNase-free 4% paraformaldehyde (PFA) for 8 hours at 4°C, then washed three times with RNase-free 1X PBS. Tissues were dehydrated sequentially in RNase-free sucrose solutions (5%, 10%, 15%, 20%, 25%, and 30% in 1× PBS), with each step performed for 2 hours, followed by incubation in a 1:1 mixture of RNase-free 30% sucrose and OCT for 2 hours prior to embedding. Samples were then embedded in OCT and stored at -80°C. Three to four embryos were embedded together in the same orientation. Sections of 10-14 µm thickness were collected for MERFISH analysis.

### MERFISH

Mouse embryos were fixed in 4% PFA overnight at 4°C. Fixed-frozen sections were washed in 1× PBS and permeabilized in 70% ethanol overnight at 4°C. Sections were washed in Sample Prep Wash Buffer (Vizgen) and incubated in Formamide Wash Buffer for 30 min at 37°C. 50-75 µL encoding probes (MERSCOPE Probe Set CP0842, Vizgen) were applied, sealed, and hybridized for 36-48 h at 37°C. After hybridization, sections were washed in Formamide Wash Buffer and Sample Prep Wash Buffer, and then embedded in 4% acrylamide gel. Polymerization was initiated with 10% ammonium persulfate and TEMED for 1.5 h at room temperature, followed by rehydration in 2× SSC. Clearing was performed using Vizgen Clearing Premix supplemented with Proteinase K (50 µL per 5 mL), with incubation at 37°C for 24 h or transparent. Cleared gels were washed and stained with pre-warmed DAPI/PolyT Reagent (10 min, 37°C), followed by washes in Formamide Wash Buffer and Sample Prep Wash Buffer. Samples were mounted in the MERSCOPE Flow Chamber and imaged on the MERSCOPE system. Imaging cartridges were activated and loaded per manufacturer protocols. Regions of interest (≤100 mm²) were selected from low-magnification mosaics and imaged using a 60× oil-immersion objective. Segmentation was performed using the Vizgen pipeline with DAPI-seeded watershed.

### MERFISH raw image analysis and cell segmentation

The MERFISH raw image analysis and cell segmentation were performed as previously described^21^. The raw image files obtained were processed via the MERlin image analysis pipeline. Cellpose2^83^ software was utilized to segment cells from the nuclear DAPI signal. The decoded RNA molecules were then partitioned into individual cells to generate single cell count matrices.

### MERFISH data processing and analysis

MERFISH cells having fewer than 5 unique genes were excluded from downstream analysis. Cells passing the filtering were then subjected to the standard processing procedure suggested by Scanpy^38^. Count normalization was performed with parameter target_sum=1e4 (sc.pp.normalize_total). Logarithmic transformation, principal component analysis (PCA), neighborhood graph construction, uniform manifold approximation and projection (UMAP), and Leiden clustering were performed using the default parameters in Scanpy. Marker genes for each Leiden cluster were identified using the function sc.tl.rank_genes_group with parameter method=”wilcoxon”; cell population annotations were subsequently determined by cross-referencing existing literature on mouse embryo development. To investigate cell population dynamics related to heart development and differentiation, mesodermal cell populations identified from the previous step were further subclustered and annotated in the same strategy as above.

### Three-dimensional reconstruction of the mouse embryos and hearts

Embryonic or heart sections on the same sample were selected using the R package gatepoints and numbered based on their spatial positions, morphology, and gene expression patterns. To reconstruct the 3D map of the mouse embryos / hearts, we utilized Spateo^23^, a computational toolkit we previously developed (**Figure 1B-1**). In brief, Spateo aligns adjacent tissue slices by integrating the transcriptional similarity between cells across slices and a spatial constraint that regularizes the spatial transformation. This dual-modal approach is implemented within a Bayesian generative framework, which robustly calculates either a rigid or non-rigid transformation while accounting for partial overlap between adjacent slices, and outputs a probabilistic mapping between adjacent slices. For input features, we used principal components analysis (PCA) features derived from the Scanpy Python package, as these provide a denoised representation of the original raw gene expression. To ensure a high quality reconstruction, we implemented a multi-stage alignment pipeline composed of the following key steps:

1. *Initial pairwise rigid alignment.* The pipeline begins with an initial rigid alignment between all adjacent sections (i.e., slice i and i+1) using Spateo’s st.align.morpho_align function. Default values are used for all parameters, that is, max_iter=200, partial_robust_level=10, batch_size=2000, rep_layer=’X_pca’, and dissimilarity=’cos’.

2. *Triplet-based consistency check.* To detect and mitigate potential misalignments from the pairwise step, we introduced a “double-check” procedure based on slice triplets (*i,i* + 1,*i* + 2). Specifically, we independently align slice *i* directly to slice *i* + 2 using the same function and parameter settings. A consistency score was then calculated to quantify the discrepancy between this direct transformation from slice *i* + 2 to slice *i* and the composed transformation obtained through the intermediate slice *i* + 1:

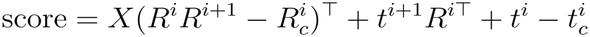

where *R* and *t* represent the rotation and translation matrices estimated from the pairwise alignments. The superscripts indicate the corresponding slice to slice transformations, while *R_c_^i^* and *t_c_^i^* are from the direct slice i to i+2 alignment. X is the normalized spatial coordinates of slice *i* + 2. When the morphology and gene expression patterns of the three sections are consistent and the alignment is reliable, this score is expected to be low. Conversely, a high score indicates potential inconsistency among the triplet. We defined a score exceeding 0.05 as indicating a significant inconsistency, and for these inconsistency triplets, alignment parameters were manually fine-tuned.

3. *Selective non-rigid adjustment.* To account for non-linear distortions inevitably introduced during tissue sectioning, we performed non-rigid alignment. This step was applied *selectively* only to slices exhibiting significant morphological differences from both their neighboring sections, as determined by manual inspection of slice overlap. In general, the adjacent sections were used as the reference slices for non-rigid adjustment. This targeted approach mitigates the effects of local tissue distortion.

4. *Global optimization.* Finally, the entire stack of aligned slices was subjected to a global refinement step using Spateo’s st.align.morpho_global_refinement function. This step optimizes all transformations simultaneously to produce the final, coherent 3D map of the mouse embryos or hearts.

5. Interpolation of the missing regions: In addition to the standard 3D reconstruction workflow, we observed that some sections had partially missing tissue due to experimental artifacts. Such missing regions may bias downstream morphology related analyses. To address this issue, we developed an interpolation-based pipeline to infer the missing information from adjacent sections. After obtaining the initial 3D reconstruction for each embryo or heart, we first identified slices with obvious missing regions by manual inspection. For each slice *i* requiring interpolation, its neighboring slices *i* – 1 and *i* + 1 were used to generate a virtual intermediate section.

Specifically, we first aligned slice *i* – 1 to slice *i* + 1 using Spateo and obtained a probabilistic mapping matrix *P*, where *P_ba_* denotes the posterior probability that cell *a* in section *i* – 1 corresponds to cell *b* in section *i* + 1. For each cell in section *i* – 1, we selected its most likely corresponding cell in section *i* + 1:

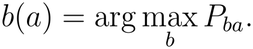

To avoid duplicated correspondences, if multiple cells in section *i* – 1 were mapped to the same cell in section *i* + 1, only the pair with the highest mapping probability was retained. This resulted in a set of one-to-one matched cell pairs,

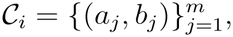

where *a_j_* and *b_j_* are matched cells from sections *i* – 1 and *i* + 1, respectively.

A virtual section *S̃_i_* was then generated by linear interpolation between the matched cell pairs.

For each matched pair, the interpolated spatial coordinate was computed as

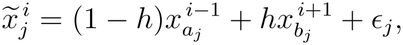

where 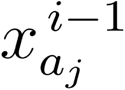 and 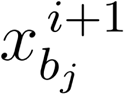 denote the spatial coordinates of the matched cells, *h* =0.5 for the middle section, and ɛ*_j_* is a small Gaussian perturbation added to the two-dimensional spatial coordinates to avoid overly regularized locations.

Ideally, the virtual section *S^∼^_i_* should approximate the complete version of the real section *S_i_*. We therefore aligned the real, partially missing section *S_i_* to the virtual section *S^∼^_i_* using the Spateo framework and estimated the posterior inlier probability for each virtual cell. Given the resulting mapping matrix *Q* between the virtual and real sections, the inlier probability of virtual cell *j* was calculated as

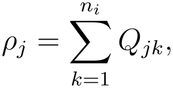

where *n_i_* is the number of cells in the real section *S_i_*. Virtual cells with low inlier probabilities were interpreted as regions present in the interpolated complete section but missing from the experimentally observed section. These cells were therefore used to define the missing region,

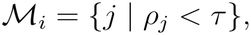

where *τ* is the threshold used to select low-confidence inlier cells.

The selected interpolated cells were then concatenated with the real section to obtain a completed representation,

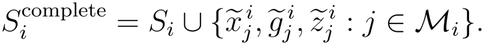

Importantly, although expression and PCA features were interpolated to facilitate alignment and missing-region detection, interpolated cells were used exclusively for morphology-related computations, such as digitalization and morphogenesis analysis. They were excluded from all gene-related downstream analyses to avoid introducing artificial transcriptional signals.

### MERFISH gene expression imputation

To further explore the atlas of mouse heart development beyond the resolution of the 506 MERFISH gene panel, we used Tangram to predict unmeasured gene expression and chromatin accessibility profile for each MERFISH cell^39^ (**Figure S6A**). We first use tg.pp_adatas to prepare both MERFISH and scRNA-seq^25,93^ dataset for downstream processing. We then called tg.map_cells_to_space and tg.project_genes with default parameters to generate a new data object with imputed gene expression. Heatmaps of newly identified markers are shown in **Figure S6D-G**. For each stage, we benchmark the imputed gene expression against measured gene expression for each cell and calculate Spearman’s rank correlation coefficient (using scipy.stats.spearmanr with default parameters), Pearson correlation coefficient (using scipy.stats.pearsonr with default parameters), and logarithmic mean absolute error (MAE). The function tg.compare_spatial_geneexp was used to calculate a spatial correlation score for each gene. To ensure accurate mapping, only cell types present in both the MERFISH and single-cell datasets were retained for Tangram imputation (**Figure S6B**), as differences in sample collection strategies between MERFISH and single-cell analyses may have resulted in certain cell types being absent from either dataset.

### Learning and quantifying the morphogenesis trajectory

To infer the most possible morphogenesis trajectory that transforms the embryo/heart from one time point to the next time point given the 4D MERFISH atlas snapshot, we leveraged the 3D pairwise alignment function, the same method used for 3D reconstruction, in Spateo to learn the underlying transformation (**Figure 6A**). However, since each embryo was only partially captured, and because osmotic pressure causes the posterior and lateral regions of the embryo to undergo relatively flexible deformations, special care was required during alignment. To address these challenges, for the E7.75 to E8.5 stages where nearly the entire embryo is captured, we restricted the alignment to relatively stable regions, including the anterior embryo encompassing the head, neural ectoderm/neural tube, cranial pharyngeal mesoderm, and heart region, while excluding the yolk sac and amnion. Moreover, because the relative spatial positioning of two embryos is not fixed, we determined their relative orientation using both cell type distributions and morphological landmarks. We further restricted the analysis to overlapping cells defined by specific cell population distributions to ensure reliable correspondence.

With these preparations, we performed spatiotemporal alignment using the Spateo function st.align.morpho_align. The inferred morphogenesis trajectory is represented by the estimated transformation, which is parameterized as a continuous vector field (**Figure 6B**). Finally, we used st.tdr.morphofield_morphometrics to compute the differential geometry of the trajectory, including morphometric features such as velocity, acceleration, curvature, curl, torsion, and divergence^23^ (**Figure 6C**).

### Correlation between morphometrics features and gene expression profiles

After obtaining the morphometric features, we correlated them with gene expression profiles (raw or imputed) to investigate the underlying molecular mechanisms (**Figure 6H-J**). Since our analysis focus was on cardiac development, we first selected cell populations related to the heart. To minimize the influence of outliers, morphometric values within the top and bottom 5% were excluded for each morphometric feature. Pearson correlation coefficients were then computed between each morphometric parameter and gene expression level across the selected cardiac cell populations.

### Gene ontology enrichment analysis

To identify biological processes associated with morphometrics features, we first ranked genes according to their correlation with morphometrics features derived from the morphogenesis analysis. For each morphometrics metric, including velocity, acceleration and divergence, Pearson correlation results between imputed MERFISH gene expression and the corresponding metric were collected from two consecutive early-stage comparisons: E7.75 to E8.0 and E8.0 to E8.2. Genes with nominal correlation P value < 0.05 in both comparisons were retained. To focus on robust associations, only genes with concordant correlation directions across the two comparisons were used. For each retained gene, the mean Pearson correlation coefficient across the two comparisons was calculated. Positively associated genes were ranked by decreasing mean correlation coefficient, whereas negatively associated genes were ranked by increasing mean correlation coefficient.

Gene Ontology enrichment analysis^94^ was performed separately for the top positively and negatively associated genes for each morphometrics metric (**Figure 6H**-**J**). Up to the top 100 genes from each ranked list were used as input to Enrichr^95^ through the Python package gseapy^96^, using mouse as the organism. Enrichment was tested against the GO Biological Process 2021, GO Molecular Function 2021 and GO Cellular Component 2021 gene-set libraries. Representative GO terms from the ranked enrichment tables were selected for visualization in the heatmap plots.

### Spatial axis digitalization

Spatial digitalization^23^ was used to establish continuous coordinates along the lateral-medial axis of the cardiogenic mesoderm, providing a quantitative framework to analyze gene expression and CCI strength dynamics along this axis (**Figure S10A**). This process began with the construction of a 3D spatial k-nearest neighbor (KNN) graph (k=30) with Spateo’s st.tl.find_neighbors function, followed by row-normalizing the resulting adjacency matrix. Boundary cells for each axis were manually selected as sources and sinks. The st.dd.digitize_general function from Spateo was then employed to compute a digital potential, assigning a continuous coordinate to each cell along the defined axis. This potential was scaled from a lower bound of 1 to an upper bound of 100, and the calculation was performed with a maximum tolerated error of 1e-7.

### Identification of spatially dynamic genes and interactions

We adopted distinct statistical methods to identify genes with expression that varied significantly along the digitized axes (**Figure 6G-K**). For gene expression, we used Generalized Linear Models (GLMs). A full model incorporating a 3-order natural cubic spline basis was compared against a reduced, constant-expression model (log (expression+1) ∼ 1) using a likelihood ratio test. This analysis was implemented with Spateo’s st.tl.glm_degs function using default parameters. Raw p-values were adjusted for multiple comparisons using the Benjamini-Hochberg (BH) method, and features with an adjusted *p-value (q-val) <* 0.05 were considered spatially dynamic.

### Statistical analysis

Statistical tests are described in the figure legends. Statistical analyses were performed using R and Python. No statistical methods were used to predetermine sample size. RNAscope *in situ* validation experiments were independently performed at least three times, with similar results. For imaging-based validation, biological replicates refer to independently collected embryos. Animals were randomly chosen from each genotype and stage; all sequencing and MERFISH samples passing predefined quality-control criteria were included in downstream analyses without additional selection; investigator blinding was not performed during collection as no subjective measurements were taken; and blinding during analysis was unnecessary given the use of unbiased software tools.

For single-cell multiome data, cluster marker genes were identified using Seurat FindAllMarkers; differential chromatin-accessibility peaks were identified using DESeq2 with Benjamini -Hochberg correction. For MERFISH data, cluster marker genes were identified using Scanpy’s rank_genes_groups with the Wilcoxon rank-sum test. Cell-count proportion differences were assessed using Fisher’s exact test where indicated. Spatially dynamic genes along anatomical axes were identified by generalized linear models comparing spline-based and constant-expression models via likelihood-ratio test; spatially dynamic ligand-receptor signals were identified using the Mann-Kendall trend test; and correlation analyses used Pearson or Spearman coefficients as indicated. For gene-set and Gene Ontology enrichment analyses, significance was calculated using the tests implemented in the corresponding software packages with multiple-testing correction where applicable.

## Resource availability

### Data availability

Raw sequencing data for the 10x single cell multiome and scRNA-seq studies are available from GEO under accession number:GSE329798. Processed multiome and scRNA-seq data are accessible from the Spatio viewer (http://4dmerfish.aristoteleo.com/index.html). MERFISH imaging data are available from Dryad (DOI: 10.5061/dryad.x69p8d00r). Source data are provided with this paper.

### Code availability

Custom code used for analyzing the datasets in this study are available upon request or on GitHub (https://github.com/aristoteleo/4D_Mouse_Heart_MERFISH_Analysis_2026). Code will be released upon the publication of this work.

## Acknowledgments

We thank the center for epigenetics at UC San Diego core for the MERFISH experiments. X.Q. acknowledges support from The Laude Institute Moonshot Seed Grant, Pantas And Ting Sutardja Foundation, and Wu Tsai Neurosciences Institute Big Ideas in Neuroscience Program.

## Author contributions

Q.Z. and N.C.C. conceived the project and designed the overall experimental strategy, and interpreted the data. X.Q., Y.L., N.C.C. and Q.Z. designed and supervised the bioinformatic analyses. X.Q. and Y.L. contributed to the conceptual development of the analytical framework and proposed key analyses strategies. Q.Z. and Y.L. organized the data, designed visualization strategies, and generated/compiled the figures. Q.Z., F.Z., J.X., and C.L. performed the experiments. Y.L., H.Z., D.Y., M.W., Q.M., E.N.F., and S.T., performed the bioinformatic analyses. D.E. provided GPU computing resources for this project. S.E. provided critical intellectual input and contributed to data interpretation. Q.Z. drafted the manuscript, and N.C.C. revised the manuscript. Q.Z. and N.C.C. prepared the manuscript with input from all authors.

## Declaration of interests

The other authors declare no competing interests.

## Notes

### Competing Interest Statement

The authors have declared no competing interest.

